# Common Principles Shape the 3D Organization of Brain White Matter

**DOI:** 10.64898/2026.12.17.773514

**Authors:** Mahsa Amirrashedi, Mariam Andersson, Alexandra Pacureanu, Maurice Ptito, Mark W. Burke, Christon Darden, Hans Martin Kjer, Tim B. Dyrby

## Abstract

Communication between different regions of the brain through white matter (WM) relies on the interplay between axons, glial cells, and vasculature, all of which are essential for reliable signaling. Yet how these components are jointly organized within intact tissue remains largely unknown. We use X-ray Nano-Holotomography to image, densely segment, and quantify this microarchitecture in 3D across six anatomically different regions of the vervet monkey brain WM. We identify shared organizational principles that give rise to microstructural motifs observed across distinct WM regions. Axons are arranged either in parallel or crossing laminae, giving rise to grid-like patterns where laminae cross. Cells – both individual soma and clustered – follow axonal organization, with the latter giving rise to chain-like arrays. Notably, perivascular cell clusters exhibit dual-axis alignment, with their largest principal direction aligned with blood vessels and their secondary axis aligned with neighboring axons, resulting in characteristic wedge-shaped cellular clusters. By contrast, vascular organization is characterized mainly by spatial proximity rather than directional alignment, with vessels branching in multiple directions to remain close to both axons and cells. The observed WM organization contrasts sharply with that of the superjacent cerebral cortex. These recurring microstructural motifs reflect shared organizational principles across architecturally and functionally diverse WM regions and provide a structural basis for understanding how WM organization shapes brain communication and function.

## Introduction

Complex brain functions rely on precise communication between distinct regions, mediated largely by saltatory conduction of action potentials along myelinated axons within the white matter (WM). However, axons do not function in isolation. Their function is continuously supported by a dynamic microenvironment shaped mainly by glial cells and vasculature. For instance, blood vessels deliver oxygen, glucose, and nutrients to brain tissue while facilitating waste removal. Perivascular spaces around these vessels serve as a conduit for fluid flow and solute transport^1^. Astrocytes maintain extracellular ion homeostasis by buffering the potassium released during axonal firing and further modulate conduction speed via astrocytes’ Ca^2+^-dependent ATP release^2^. Oligodendrocytes form and maintain the myelin that insulates axons and further support axons metabolically by passing metabolites such as lactate and pyruvate to the axons they wrap^3,4^. Microglia, in turn, are crucial in removing abnormal myelination and modulating myelin organization^5^. Recent evidence indicates that the role of WM glia extends far beyond structural and metabolic support for axons^6^. Direct contact between glia and axonal excitable domains raises the possibility that glia may play a role in modulating axonal function as well^6,7^. The importance of these interactions is further underscored by their disruption in WM diseases, including cerebral small vessel disease^8,9^, neurodegenerative disorders^9–12^, age-related cognitive decline^13–15^ and even in psychiatric disorders^4^, among others. Despite the close functional interdependence among principal components of WM (i.e., myelinated axons, glial cells, and blood vessels), we still know little about how they are spatially organized relative to one another within the tissue, or whether common principles govern their organization.

Addressing this question poses two major challenges. First, unlike the cerebral cortex, which can be stratified into columns and layers^16^, the WM exhibits more architectural complexity. WM axons cross, merge, diverge, and intermingle in 3D, giving rise to markedly different fiber architectures across functionally different regions of the brain^17,18^. Second, the anatomical structures of interest span several orders of magnitude in terms of size and organization. For instance, individual axons vary widely in diameter (∼0.1–10 µm)^18–24^ with axonal fasciculi extending up to millimeter scales^25^. Cell bodies are typically ∼4–12 µm^19,26^ in diameter and form clusters up to 200 µm in length^27^ and 10,000 µm³ in volume^19^. The diameter of WM vessels ranges from a few micrometers for capillaries to more than hundreds of micrometers for larger vessels^19,28–30^. Resolving both the individual structures and the architecture they collectively form therefore requires 3D imaging that combines sub-micrometer resolution with a sufficiently large field of view (FOV).

Conventional imaging meets only a part of these requirements. For instance, MRI provides whole-brain coverage but only at mm-scale resolution. Electron microscopy (EM) offers ultrastructural resolution, but acquiring FOVs on the scale of hundreds of micrometers is extremely time-consuming and prone to preparation and imaging artifacts, usually limiting studies to single brain regions^22,31^ or small volumes^32^. Other approaches infer fiber pathways from anisotropic light scattering^33^ or from cellular morphology and arrangement in Nissl-stained tissue^34,35^. While each technique provides complementary views of WM, none of them directly resolves individual microstructures at the FOV required to assess their spatial organization. Synchrotron X-ray nano-holotomography (XNH), a phase-contrast tomographic technique, enables 3D reconstruction of tissue samples at subcellular resolution without extensive sample manipulation. It covers large FOVs of hundreds of micrometers in only a few hours, making it an ideal candidate for mapping tissue microarchitecture. Andersson *et al*.^19^ traced 54 axons in an XNH volume of the monkey brain splenium and showed that axonal morphology is influenced by its surrounding microenvironment. Kjer *et al*.^36^ also applied structure-tensor analysis to XNH of WM in monkey and mouse brains to infer tissue anisotropy and rough axonal orientation across imaging scales.

Here, we use synchrotron X-ray nano-holotomography (XNH) to map axons, cells, and blood vessels in samples extracted from six anatomically different regions of a vervet monkey brain WM, at an isotropic voxel size of 75–100 nm and over FOVs up to ∼200 × 200 × 700 µm³. The six regions differ in terms of axonal organization and proximity to the cerebral cortex. These include the genu, midbody^36^, and splenium^19^ of the corpus callosum; the crossing fibers of the anterior centrum^36^; the subcortical U-fibers; and a sample spanning V1 cortex and the subjacent WM. Across these regions, we densely segment thousands of axons and cells together with the entire vasculature^37^ yielding, to our knowledge, the first 3D reconstruction of all three principal WM components across multiple regions in such large FOVs. This enables us to ask: (1) How do the morphology and organization of each component vary across regions? (2) How is each component positioned and oriented relative to the others (i.e., joint organization), and how consistent are these relationships across WM regions? (3) How do microstructural organization and morphology differ between WM and cerebral cortex, as seen in the sample spanning both? In answering these questions, we show that there exist common principles governing the organization of axons, cells, and blood vessels that give rise to microstructural *motifs* across and exclusive to WM. We further show that this organization and morphology differ from those of the cortex.

## Results

### 1.1 The 3D microstructural landscape of WM

To investigate the 3D organization of microstructures within the WM, we biopsied 1-mm-diameter samples from six different regions of the vervet monkey brain: five samples were extracted from WM and one sample from V1 cortex and the subjacent WM (i.e., WM–cortex sample). The WM samples include three subregions of the corpus callosum (genu, midbody^36^, and splenium^19^); the anterior centrum semiovale^36^ (a deep WM region characterized by three intersecting axonal pathways); the subcortical U-fibers (a superficial WM immediately beneath the cerebral cortex). The anatomical location from which these samples were biopsied is shown in Figs. S1A and S2. All samples were prepared following the same protocol given previously^19,36^ and scanned at beamline ID16A of the European Synchrotron Radiation Facility (ESRF) using XNH at an isotropic voxel size of 75–100 nm^19,36^. From each region, several XNH volumes were collected and stitched, as shown in Fig. 1A. The only exception was the WM–cortex sample, for which a larger FOV was first acquired at a voxel size of 550 nm at beamline P10 PETRA III of Deutsches Elektronen-Synchrotron (DESY) to locate the region of interest as highlighted by a dashed orange cylinder in Fig. 1B. A higher-resolution XNH of the selected subregion was then acquired with an isotropic voxel size of 100 nm at ESRF (Fig. 1C).

**Figure 1.**
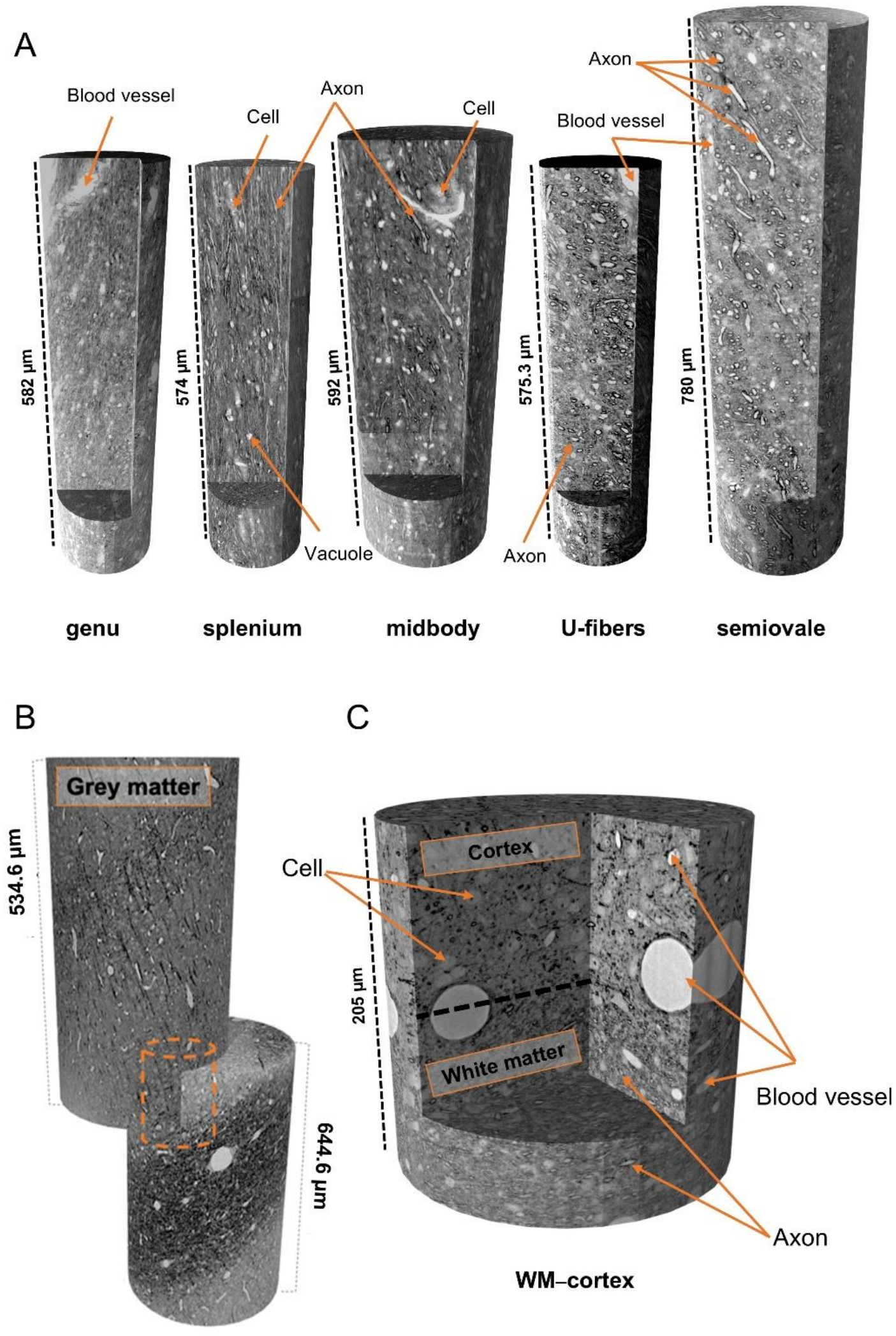
Overview of the XNH volumes acquired from multiple regions of the vervet monkey brain. (**A**) From left to right, XNH volumes from genu, splenium, midbody, U-fibers, and anterior centrum semiovale. For each region, we acquired multiple XNH volumes with a 75-100 nm voxel size at beamline ID16A of the ESRF and stitched them to extend the FOV. (**B**) Two overlapping XNH volumes from V1 cortex were acquired at beamline P10 of DESY at a 550 nm isotropic voxel size and larger FOVs of 900 × 900 × 534.6/644.6 µm^3^ to locate the region of interest, which is highlighted with a dashed orange cylinder. (**C**) The same sample was imaged at higher resolution at ESRF with a 100 nm isotropic voxel size and a smaller FOV. The black dashed line marks the boundary between WM and cortex. Microstructures of interest are indicated by arrows.

Within the XNH volumes acquired from WM (i.e., the corpus callosum, centrum semiovale, and U-fibers), four structures were distinguished by contrast and morphology: myelinated axons, cells, blood vessels, and vacuoles^19^. As expected, myelinated axons were the most abundant structures observed in WM, appearing as long tubular structures encased by a dark, osmium-stained myelin sheath. The apparent diameter and orientation of axons varied across regions, as evidenced in Fig.1A. In the corpus callosum, axons were mostly aligned and thus had near-circular cross-sectional profiles in 2D slices^19^. In contrast, in the centrum semiovale and U-fibers, oblique cross-sections were also observed as axons crossed the volume in multiple directions, some oriented perpendicular and others running obliquely or longitudinally. Larger axons were more prevalent in the centrum semiovale and U-fibers. Axons in the genu were the most challenging to resolve.

Cells were identified by their near-spherical shape and the presence of dense heterochromatin within a paler nucleoplasm^19^. Although XNH did not allow us to resolve cell type, the cells residing in WM are mostly glia, with a small number of interstitial neurons possibly included^19^. Neither the cell membranes nor processes could be reliably and robustly identified. Blood vessels were the largest structures observed and appeared as branching tubes with bright lumina as they were cleared during perfusion fixation. Vacuoles were likewise bright and sharply bounded but were distinguished from blood vessels by their smaller size and spherical shape. Vacuoles were typically found adjacent to axons^19^ and occasionally near cell bodies.

To quantify microstructural morphology and organization, we first segmented myelinated axons, cells, blood vessels, and vacuoles using the deep-learning method described by Amirrashedi *et al*^37^. The 3D joint segmentation of these structures across different regions is shown in Fig. S1B–G. Because our XNH data had a low signal-to-noise ratio (SNR), segmentation was performed on downsampled data at an isotropic voxel size of 375–500 nm. At this resolution, the smaller structures, such as axons typically below ∼1 µm in diameter, cellular processes, myelin, and unmyelinated axons, could not be segmented or quantified robustly and were therefore excluded from the analysis (see Methods). Across WM samples, the resolved structures occupied volume fractions of 0.4–1.23% for vacuoles, 0.5–1.5% for blood vessels, and 3–6% for cell bodies. The axonal volume fraction ranged from 5–7.4%, except in the genu, where myelinated axons larger than ∼1 µm were scarce and therefore axons occupied only 0.4% of the tissue volume.

In the WM–cortex sample, two tissue compartments were readily distinguished by their microstructural composition (Fig. 1C). The subcortical WM was dominated by axons, while the cortex was dominated by cell bodies. Overall, the volume fractions of blood vessels (4.83%) and cells (9%) were higher in this sample than in the other WM samples, whereas the axonal volume fraction was relatively lower (2%). This was because approximately half of this sample consisted of cerebral cortex, where myelinated axons are less abundant. Vacuoles were not present in this sample, which, unlike the others, was embedded in paraffin rather than Epon. Therefore, we consider vacuoles tissue-preparation artifacts and report all analyses of vacuoles only in the SI (Fig. S3, Table S1).

Across all regions, we observed consistent organizational interplay among axons, cells, and blood vessels despite regional differences in axonal architecture, morphology, coherence, and proximity to the cerebral cortex. Starting with axons, we next examine the morphology and organization of each component individually and assess their joint organization, i.e., how the organization of each component relates to the others. Finally, by analyzing the WM–cortex sample, we explore how microstructural organization, density, and morphology differ between two brain compartments (i.e., WM and superjacent cerebral cortex).

### 1.2 Regional variations in axonal organization and morphology within WM

Axons were analyzed at two complementary scales: *the mesoscale*, representing bundle-level organization of axons within the whole volume, and *the microscale*, reflecting the morphological characterization of individual axons. The 3D instance segmentation of axons^37^ color-coded by diameter is illustrated in Fig. 2A. As shown, axonal morphology varies across different WM regions at both scales.

**Figure 2.**
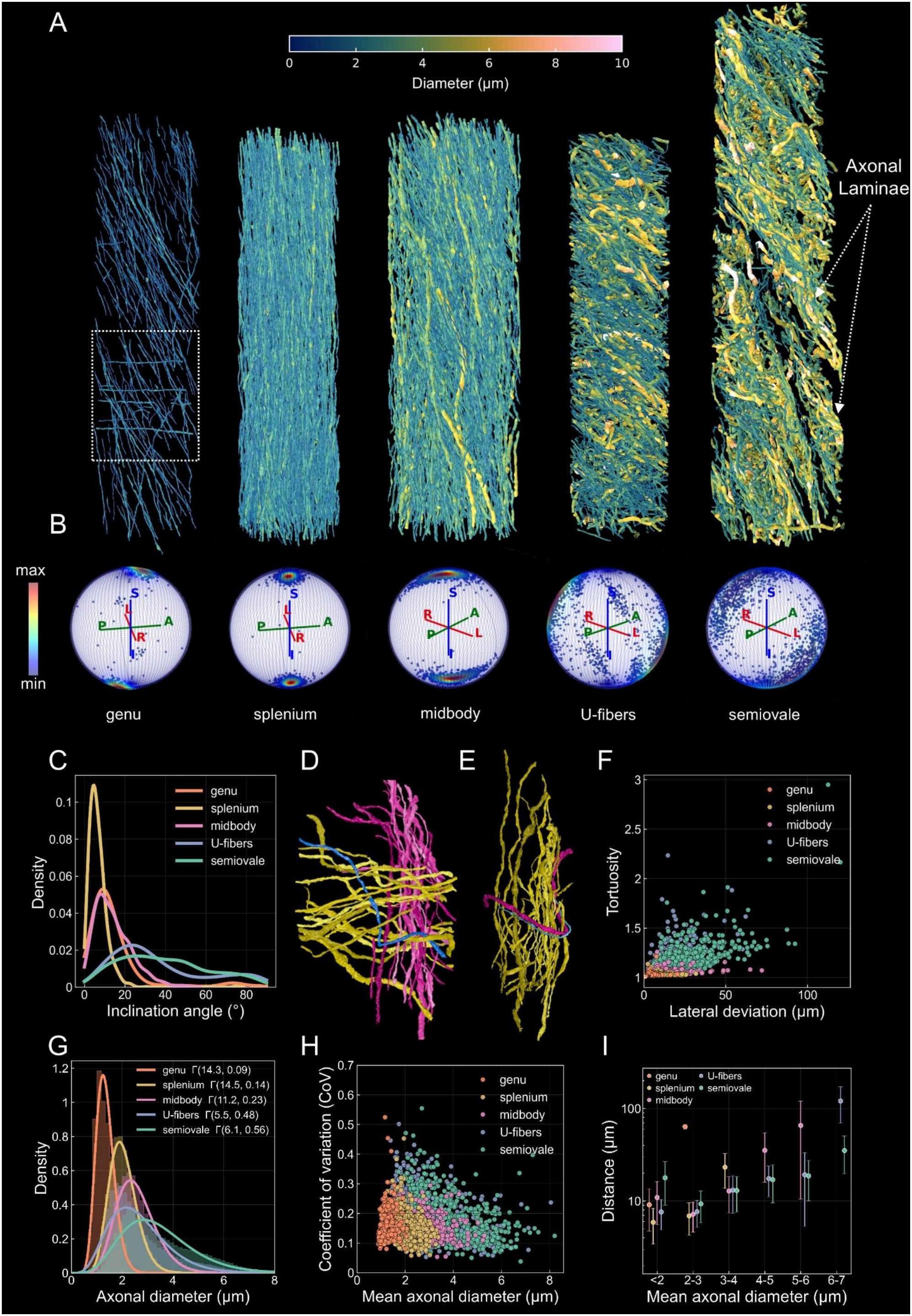
Regional organization, orientation and morphological properties of axons. (**A**) 3D reconstruction of axons across five WM regions (centrum semiovale, U-fibers, midbody, splenium, genu), color-mapped by their 3D diameter with shared colorbar (0–10 µm) at the top. The genu appears sparser because most axons projecting to the genu fall below the reliable segmentation threshold. The dashed box shows axons running perpendicular to the dominant axonal direction in the genu. (**B**) Distribution of axonal orientations for each region, shown on the unit sphere; each point is the principal direction of a single axon (plotted as antipodal pairs), and surface color encodes the relative orientation density. Arrows indicate the orientation of the sample (S/I, superior–inferior; A/P, anterior–posterior; L/R, left–right. (**C**) Distribution of axonal inclination angle relative to the mean axonal direction. (**D**) Two laminae, shown in yellow and magenta, interweave, and crossing axons form a grid-like pattern; the axon highlighted in blue makes a sharp 90° turn and traverses both crossing populations. (**E**) Example of axons (magenta and blue) bending with ∼30 around adjacent laminae (yellow), appearing to enclose them. (**F**) Tortuosity versus maximum deviation of axons from a straight path connecting two axonal end points (amplitude of axonal deviation), one point per axon, colored by region. (**G**) Axon diameter distributions (ADD) per region (gamma fits; Γ shape and scale parameters indicated). (**H**) Within-axon coefficient of variation (CoV), quantifying along-axon diameter variation, against mean axon diameter (mean AD). (**I**) Average surface-to-surface distance between each axon and the nearest axon of the same diameter range, with error bars showing the standard deviation.

#### 1.2.1 Axons form grid-like crossings and are organized into laminae

In the corpus callosum, axonal architecture was homogeneous, with most axons aligned along one main direction, though we observed a few axons that were orthogonal to this dominant direction. Examples of these orthogonally running axons in the genu are indicated by a dashed box in Fig. 2A. In all callosal samples, the fiber orientation distributions (FODs) exhibited a single dominant orientation (Fig. S4), represented on the unit sphere by two compact antipodal poles (Fig. 2B). We used the orientation dispersion index (ODI) and dispersion anisotropy (DA) to quantify the spread and shape of the FODs, following the method described previously^36^. As expected, ODI values were low (0.04, 0.01, and 0.03 for the genu, splenium, and midbody, respectively), indicating minimal dispersion and high alignment of callosal axons. Individual axons deviated only slightly from the mean bundle direction (median inclination 5.75°–12.45°; Fig. 2C, Table S2). Among the callosal subregions, axons were most tightly aligned in the splenium. Although overall dispersion in the corpus callosum was small, it was not isotropic. In the genu and midbody, FODs were elongated (Fig. S4), and DA values were high (DA = 0.79 and 0.97, respectively), indicating that dispersion was confined to a single plane. This is consistent with a laminar, sheet-like organization of axons^36^ in which axons exhibit dispersion within the laminar plane.

By contrast, the centrum semiovale and U-fibers exhibited more complex crossing-fiber architectures. In both regions, axonal orientations were heterogeneous across the unit sphere (Fig. 2B), resulting in wide FODs (Fig. S4) and larger deviation of axons from the main bundle direction (Fig. 2C). In the U-fibers, the inclination-angle distribution showed two partially overlapping peaks, which may represent superficial fibers connecting adjacent gyri and a secondary fiber population running beneath the gyri^33^. We roughly separated these two axonal populations, finding the angle between their mean directions to be high ∼80° (Fig. 2C). Of all regions examined, the centrum semiovale showed the broadest orientation distribution, likely because several major pathways^18,36^ including corticospinal projections, interhemispheric callosal fibers, and association fibers of the superior longitudinal fasciculus intersect in this region.

In the complex crossing-fiber regions, ODI or DA are not reported since these measures assume a single-fiber population^36^. Visual inspection nonetheless showed that axons were organized in laminae (Fig. S5). Axonal laminae in the centrum semiovale are shown with white arrows in Fig. 2A, with close-up views from laminae illustrated in Fig. 2D, E. In both crossing-fiber regions, we observed stacks of parallel laminae (Fig. S5A, C), although the exact boundaries between adjacent laminae were difficult to define due to intermingling axons. In the centrum semiovale, cells and blood vessels were observed between some of the parallel laminae (Fig. S5C). In addition to parallel laminae, we observed laminae with different orientations in both crossing-fiber regions. Crossing laminae often intersected at steep angles (∼80°), and their axons crossed in a grid. Fig. 2D shows a close-up of the grid-like crossing formed by axons from two intersecting laminae in the centrum semiovale. A similar grid crossing of axons was also observed in the U-fibers (Fig. S5B; laminae are shown in different colors).

#### 1.2.2 Different WM regions exhibit distinct axonal trajectories and morphologies

Axonal morphology was characterized, with metrics including axonal diameter, cross-sectional eccentricity, and trajectory variation along the axonal length, which are summarized in Table S2.

##### 1.2.2.1 Axons remain straight in the corpus callosum but bend around crossing laminae in complex crossing-fiber regions

The highly coherent organization of the corpus callosum was also reflected in individual axonal trajectories, which were quantified by tortuosity and lateral deviation from a straight line (see Methods). Callosal axons were near-straight, with low tortuosity (median 1.02–1.04; Fig. 2F) and small deviations from the straight line (median 1.9–6.9 µm; Fig. 2F), comparable to the diameters of cells and blood vessels and consistent with local deflection of axons by neighboring microstructures along their trajectories^19,36^. In the U-fibers and centrum semiovale, median tortuosity and lateral deviation were higher than those of callosal axons (tortuosity: 1.06 and 1.09; deviation: 7.3 and 13.4 µm; Fig. 2F). Most axons still followed near-straight paths, but some arced as they passed or crossed neighboring laminae. In the centrum semiovale, we observed a few axons that curved sharply by ∼30° around an adjacent lamina, bracketing it on both sides (examples are shown in Fig. 2E; in blue and magenta). Another example of a sharp bend is the blue axon in Fig. 2D, which turns ∼90° while traversing two crossing laminae. Note that laminae are shown in magenta and yellow.

##### 1.2.2.2 Axonal diameter varies across WM regions, whereas relative diameter variability and cross-sectional shape are largely conserved

We characterized axonal diameters by 3D axonal diameter distributions (ADDs) and the mean axonal diameter (mean AD) of individual axons. We obtained 3D ADDs by pooling diameter measurements sampled along the length of all axons within each region. The pooled measurements were then fitted with a gamma distribution and shown in Fig. 2G. Since XNH-derived ADDs included only axons larger than ∼1 µm in diameter, we assessed the prevalence of smaller axons using 2D EM of samples taken from ten regions across the anteroposterior length of an age-matched monkey corpus callosum (Fig. S6A). The EM-derived ADD histograms for ten subregions are shown in Fig. S6B. The fitted gamma distribution of the EM-derived ADDs shows modes around 0.44–0.62 µm, confirming that our XNH-derived ADDs only capture the tail of the full ADD present in WM. In what follows, we refer to the XNH-derived 3D ADD as simply “ADD”.

Within the corpus callosum, the genu had the narrowest ADD tail and the smallest diameters (median 1.14 [IQR 1.04–1.37] µm), increasing through the splenium (1.87 [1.66–2.18] µm) to the midbody (2.37 [2.02–2.76] µm), following the same trend observed for EM-derived ADDs in corresponding regions (Fig. S6C). The U-fibers had a median comparable to that of the midbody (2.11 [1.74–2.85] µm) but a broader, flatter distribution spanning a wider range of axonal diameters. Of all regions, the centrum semiovale had the broadest ADD (median 2.85 [2.31–3.93] µm) with a long tail, with some axons reaching ∼10 µm in cross-section.

For each axon, we defined mean AD as the average of diameter measurements along its trajectory. Mean AD (Fig. 2H) mirrored the regional pattern seen in pooled ADDs (Fig. 2G), with larger values in the centrum semiovale and U-fibers and smaller values in the callosal regions, particularly the genu.

Axonal diameter varied along single axons. The standard deviation of diameter (SD) along the axon was slightly larger for larger-caliber axons^19^. However, the coefficient of variation (CoV), defined as SD/mean AD, was consistent across regions, with a median of ∼0.15 (Fig. 2H, Table S2), implying that a typical axon varies by ∼15% of its mean diameter. Cross-sectional eccentricity was likewise comparable across regions (median ∼0.7; Table S2). The only exception was the genu, which showed slightly more circular cross-sections and a median eccentricity of ∼0.62. The 2D EM-derived eccentricity fell within a similar range, with a median of 0.68 to 0.74 across ten subregions within the corpus callosum.

##### 1.2.2.3 Larger axons are dispersed among smaller ones

Finally, we examined how axons of different diameters were spatially dispersed. For each axon, we measured the mean surface-to-surface distance to the nearest axon within the same diameter range. As shown in Fig. 2I, spacing and its variability increased with mean axonal diameter across regions. Large-caliber axons therefore did not form bundles of their own but were spaced apart and dispersed among the more numerous thinner axons.

### 1.3 Cellular organization within WM

Cells were either distributed individually or formed clusters of varying size (Fig. 3A, B). The distance between the center of two neighboring cells was consistent across regions and had a median of 15.6–18 µm (Fig. 3C). Two cluster types were particularly conspicuous for cells: elongated clusters consisting of several individual cells arranged in rows running parallel to neighboring axons (light blue, Fig. 3A) and perivascular clusters abutting blood vessels (dark blue, Fig. 3A). To confirm XNH observations, we further examined Nissl-stained sections from an age-matched vervet monkey brain (Fig. 3B). Zoom-in views of the corpus callosum and centrum semiovale from the Nissl-stained brain in Fig. 3B shows the same cellular motifs: chains of densely stained nuclei (blue arrows) following a consistent direction, likely axonal; increased nuclear density (red arrows) around blood vessels; and individual nuclei (green arrows). However, because Nissl sections are 2D, it was not possible to confirm the exact 3D findings derived from XNH, as described in detail in the following sections.

**Figure 3.**
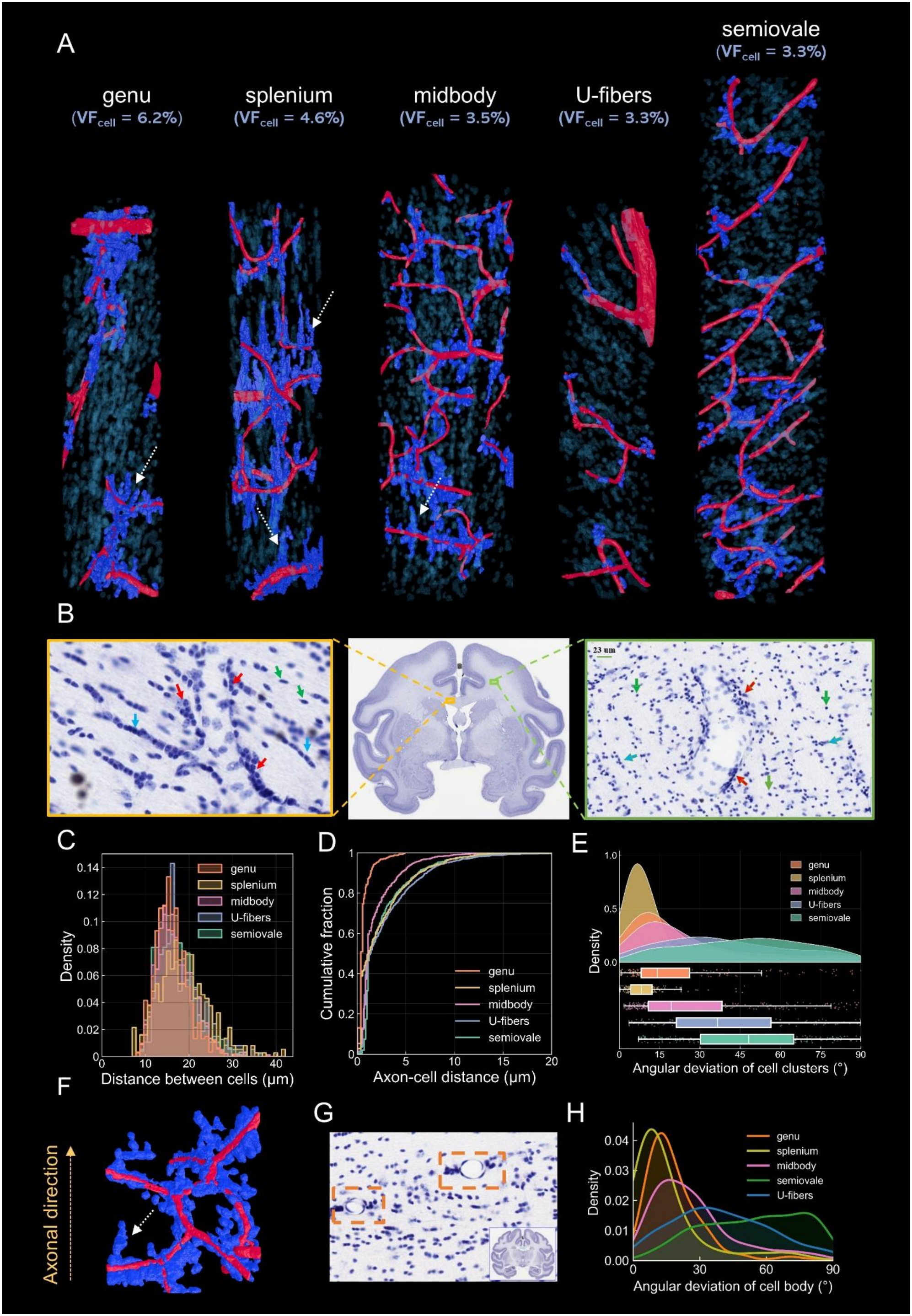
Spatial organization and morphology of cells across WM regions. (**A**) 3D reconstruction of segmented cells (blue) and blood vessels (red) across WM regions, with cell volume fractions (VF_cell_) indicated above each region. Perivascular cells and clusters are highlighted in dark blue. White arrows indicate perivascular clusters aligned with both axons and vessels, forming triangular, wedge-like shapes in 3D (**B**). Nissl-stained sections from an age-matched monkey brain: the central image shows the whole coronal section, with zoom-in views of the selected regions: the corpus callosum (left) and crossing fibers of deep WM (right). Arrows indicate elongated chains of nuclei (blue), increased nuclear density around blood vessels (red), and individual nuclei present within the tissue (green). Scale bars: 23 µm. Nissl-stained images are selected from (BrainMaps: An Interactive Multiresolution Brain Atlas; brainmaps.org, #330, zoom level = 9). (**C**) Center-to-center distances between neighboring cells. (**D**) Cumulative distribution of the minimum surface-to-surface distance between axons and the nearest cell. (**E**) Angular deviation of chain-like cellular clusters (excluding perivascular clusters and single cells) from the mean direction of the 15 nearest axons. White lines in box plots indicate the median. (**F**) Close-up of a perivascular cell cluster (cells, blue; vessel, red) from the genu, showing cell bodies situated on particular sides of the vessel wall and extending outward along the local axonal direction, with a white arrow pointing to the resulting wedge-shaped motif. (**G**) The same motif is found in the Nissl-stained corpus callosum of the age-matched monkey brain (brainmaps.org, #388, zoom level = 9). (**H**) Angular deviation between the major axis of the individual cell body and the average of the nearest 15 axonal directions.

#### 1.3.1 Cells organize differently along axons and blood vessels

Cells exhibit a close spatial association with axons across XNH volumes, with over 80% of axons located within ∼5 µm of a cell body, and almost all axons had a cell within ∼10 µm (Fig. 3D). As stated earlier, cells were frequently organized in linear chains along the axons, a pattern most evident in the corpus callosum. To further characterize these chain-like clusters, we first isolated them from the remaining cells (single cells and perivascular cells), as detailed in the Methods. The median length of these clusters ranged from approximately 22 to 30 µm across different regions, with some instances reaching up to ∼120 µm (Fig. S7A). The center-to-center spacing between adjacent clusters ranged from ∼22 to 25 µm (Fig. S7B). To quantify the orientation of clusters relative to axons, we calculated the angle between the principal axis of each cluster and the mean direction of its nearest 15 axons. In the corpus callosum, clusters aligned closely with the axonal trajectory, exhibiting median angles of 8.3°, 14.2°, and 19.4° between clusters and adjacent axons in the splenium, genu, and midbody, respectively (Fig. 3E). The alignment between cell clusters and axons was most pronounced in the splenium, characterized by the highest axonal coherence, as evidenced by the narrower inclination angle histograms depicted in Fig. 2C. The callosal subregions exhibited a linear, highly anisotropic cluster morphology, characterized by median fractional anisotropy (FA) of 0.86, 0.88, and 0.82 in the genu, splenium, and midbody, respectively.

In the U-fibers and centrum semiovale, we still observed a similar chain-like arrangement of cells, but the clusters were less linear than in the corpus callosum, as reflected in lower FA values (median FA = 0.79 in the U-fibers and 0.78 in the centrum semiovale). This suggests that the arrangement of cells within the clusters conforms to the more complex fiber architecture. Quantifying the alignment between axons and cell clusters in crossing-fiber regions proved challenging due to the non-linear morphology of the clusters and lack of a well-defined directional orientation. This was perpetuated by the existence of multiple mean axonal orientations. The angular deviation between the cluster orientation and adjacent axons was therefore greater than in callosal samples, with median angles of 36.6° and 48.2° in U-fibers and the centrum semiovale, respectively.

We also observed large clusters of cells abutting blood vessels. These perivascular clusters were present in all WM regions in varying densities, accounting for 31–46% of the segmented cellular volume in the corpus callosum, 23% in the centrum semiovale, and 9% in the U-fibers. Interestingly, perivascular clusters aligned with both vessels and axons, with cell bodies preferentially positioned along the two mirrored faces of the vessel wall that run parallel to the axonal direction and extend outward (Fig. 3F, close-up in the genu). In the corpus callosum, this produced a characteristic wedge-like pattern, with a broad base against the vessel that tapered along the axons, highlighted by the white arrows in Fig. 3A, F. Nissl sections from the corpus callosum of age-matched monkeys showed the same motif, with nuclei bunched on one side of a vessel and trailing off along the axonal direction (Fig. 3G).

#### 1.3.2 Individual cell bodies were oriented along nearby axons

To characterize the morphology of individual cells in the WM samples, we analyzed over 200 well-separated cells per region, totaling 1,857. The morphological characteristics of cells are summarized in Table S3. The median volume-equivalent diameter of the cell bodies was ∼7–8.5 µm across regions, consistent with the smaller size of nuclei segmented from the Nissl-stained brain tissue, which showed a median of ∼3.5–4 µm in the corresponding regions (Fig. S8A, B). Cell bodies were moderately elongated, characterized by a mean sphericity of 0.85 ± 0.04, an elongation ratio of 1.53 ± 0.37, and an FA of 0.40 ± 0.16 across the examined regions. The longest cell axis had a median length of ∼9–10 µm (Table S3) and tended to align with the direction of the neighboring axons, most prominently in the corpus callosum (Figs. 3H and S9): the median angle between the long axis of the cell and its neighboring axons was 15.4°, 10.4°, 22.3°, 37.4°, and 56.2° for the genu, splenium, midbody, U-fibers, and semiovale, respectively.

#### 1.3.3 Regional variation in cellular volume reflects differences in cell density

We observed differences in cellular volume fraction across WM regions, with the highest values recorded in the genu (6.2%), twice those in other WM samples. Given that cell diameter and morphology remained consistent across regions, the observed variation likely reflects differences in cell density. We could not assess cell number density in the given XNH volumes, as individual cells within dense clusters could not be separated. We therefore verified variation in cell density across different regions by analyzing Nissl-stained sections from an age-matched monkey, which showed that cell density varies across distinct WM tracts (Fig. S8A, top row). Notably, in regions matched to the sampling locations of XNH samples, Nissl-based cell density followed a regional pattern similar to that of the XNH-derived volume fraction (Fig. S9C). Regional differences in cell density therefore account for the variation in cellular volume fraction observed in XNH.

### 1.4 Blood vessels form a multidirectional network that maintains proximity to axons and cells

Blood vessels formed a sparse, branching tubular network that traversed the XNH volumes in many directions (Fig. 4A). The volume fraction of blood vessels varied across regions yet remained consistently low (<1.5%). Most branches were small and had mean luminal diameters of 4–8 µm (median ∼5–8 µm across regions; Fig. 4B). The genu and U-fibers contained fewer but larger branches, including a few with mean diameters above 15 µm, in contrast to the more densely branching vasculature observed in other regions (Fig. 4A).

**Figure 4.**
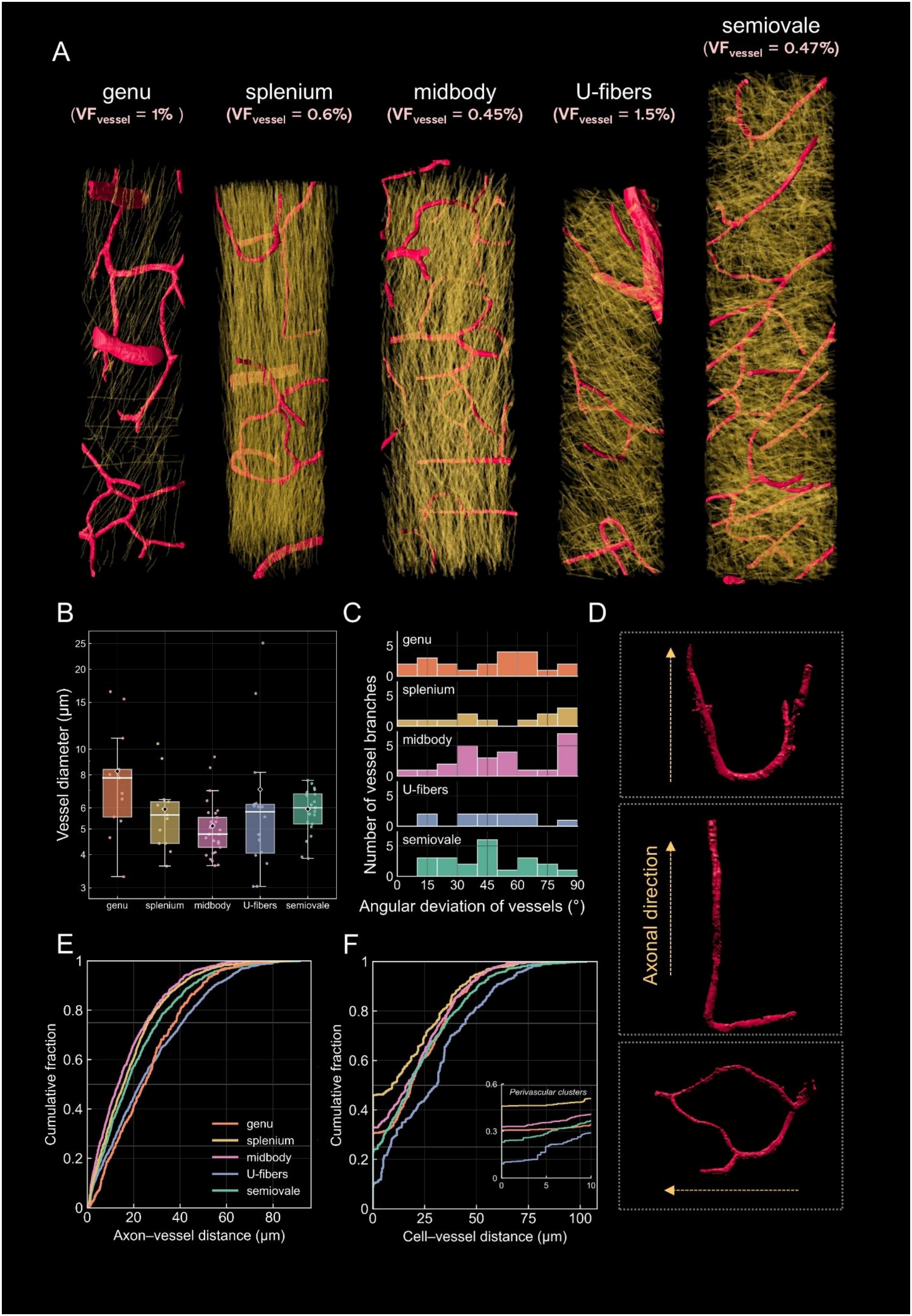
Vascular organization and morphology across WM regions. (**A**) 3D reconstruction of blood vessels (red) and axons (yellow), along with vascular volume fraction (VF_vessel_) given above each region. (**B**) Box plots showing the diameter of each blood vessel branch across different WM regions; each point represents the mean diameter calculated along a single vessel branch. White lines in the box plots indicate the median. (**C**) Angular deviation between each vessel branch and the mean axonal direction of the respective region. (**D**) Close-up view of representative blood vessel branches from the splenium showing partial alignment with axons due to their U-shaped (top panel) and L-shaped (middle panel) trajectories. An example of vessels forming loops along the axonal direction (bottom panel). Yellow arrows indicate the mean axonal direction. (**E**) Minimum distance between the axons and the nearest point on the vessel surface. (**F**) Minimum distance between each cell and the surface of the nearest vessel branch, with the inset highlighting perivascular clusters.

Quantifying vessel orientation relative to axons was less straightforward than for cells because the vasculature forms a continuous network without a clearly defined orientation. Therefore, we isolated individual vessel branches between successive branching points and measured the angle between each branch and the mean axonal direction in the sample. As shown in Fig. 4C, in each sample, a few branches aligned with the axonal direction, with small angular deviations (<30°), but overall vessels did not show consistent alignment with axons. Some branches aligned with axons only for part of their path. Examples of these partially aligned vessels with U- or L-shaped trajectories are presented in the upper and middle panels of Fig. 4D, respectively. Notably, some vessels formed closed loops along the axons (Fig. 4D, bottom panel). We next asked whether this multidirectional organization of vessels was accompanied by spatial proximity to the surrounding structures. For this, we measured the minimum Euclidean distance between each axon and the nearest vessel surface (Fig. 4E). The same was done for cells (Fig. 4F). Across regions, more than half of axons were located within ∼25 µm of a vessel and ∼80% of them within ∼50 µm (Fig. 4E). Interestingly, ∼30% of the cellular volume was within ∼5–10 µm of a vessel that partly corresponds to the perivascular clusters described above and ∼80% within ∼60 µm (Fig. 4F). The maximum distance from vessels was found to be ∼ 90 µm for axons and ∼103 µm for cells. Regional differences were also observed (Fig. 4E–F). For instance, the distance between axons/cells and the vessel was relatively larger in the U-fibers. This is because each XNH volume captures only part of the WM vasculature. The larger distances may therefore reflect the sparse number of vessel branches captured within the XNH FOV rather than a true reduction in vascular density in the corresponding region. For the same reason, the long tails of the distributions in Fig. 4E, F may account for axons and cells whose nearest vessel lies just outside the reconstructed XNH FOV.

### 1.5 Sharp shift between WM and cortical GM

To further examine how microstructural morphology and organization differ between WM and cortical gray matter (i.e., cerebral cortex), we imaged a sample from V1 visual cortex spanning both. Fig. 5A shows 3D reconstructions of axons, cells, and blood vessels from two different rotational views of this sample. The boundary between the two brain compartments coincided with a large blood vessel with a mean diameter of ∼30 µm. Below this large vessel, WM was readily identified by a high density of myelinated axons; above, cortex was identified by sparse myelinated axons and numerous cell bodies. For further analysis, we defined the region below the vessel as WM and the region above it as cerebral cortex.

**Figure 5.**
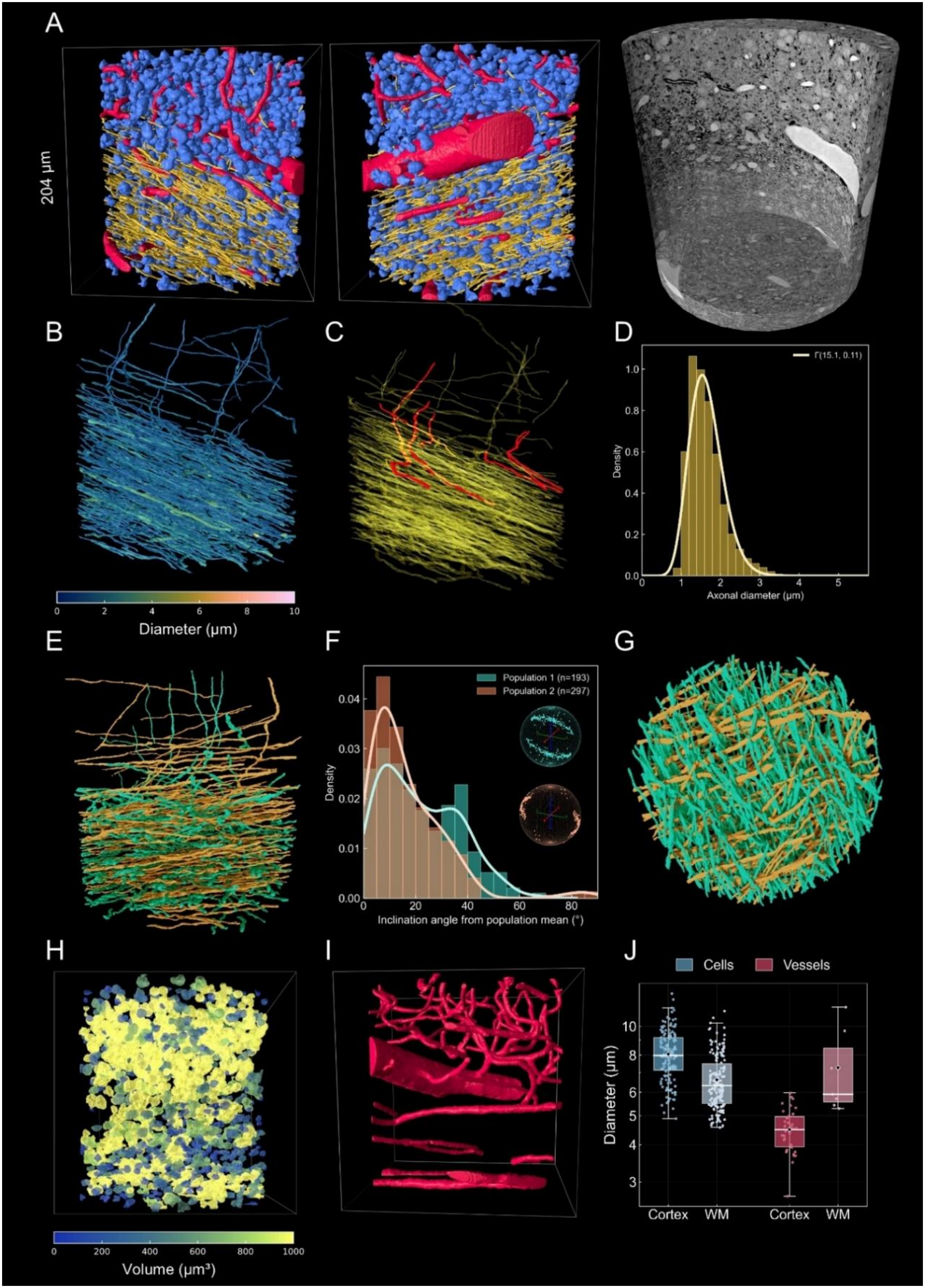
Microstructural reorganization and morphology in the WM–cortex sample. (**A**) 3D reconstruction of axons (yellow), cells (blue), and blood vessels (red) from two different rotational views of the WM–cortex sample, along with a cutaway interior view of the corresponding 3D XNH volume on the right. (**B**) 3D reconstruction of axons colored by diameter. The colorbar shows diameters between 0 and 10 µm. (**C**) Subset of axons (red) that traverse the cortex along straight trajectories before turning sharply upon entering the WM and joining the subjacent WM laminae (yellow). (**D**) Gamma-fitted ADD histograms within the whole sample. (**E**) Axons assigned to the two dominant orientation populations (teal and orange). (**F**) Distribution of inclination angles relative to each population’s mean orientation (population 1, n = 193; population 2, n = 297); insets show the corresponding orientation distributions on the unit sphere. (**G**) Grid-like crossing of axons from the top view of the sample. (**H**) 3D reconstruction of segmented cells and clusters colored by volume (µm³). (**I**) 3D reconstruction of blood vessels showing sharp differences in vascular morphology between two brain compartments. Vessels are sparse and mainly straight within the WM but more tortuous and dense in the cortex. (**J**) Box plots comparing vessel and cell diameters between the two brain compartments, with white lines marking the median.

The organization and morphology of axons in this sample are depicted in Fig. 5B–G. Myelinated axons were about ten times more abundant in the WM than in the cerebral cortex, occupying 3.7% of the WM and only 0.36% of the cerebral cortex. The 3D reconstruction of axons, color-coded by diameter, is shown in Fig. 5B, and the corresponding gamma-fitted ADDs are given in Fig. 5D. Axons in this sample were thin (median diameter 1.51 µm, IQR 1.33–1.75 µm; Fig. 5D) and nearly straight, with a median tortuosity of 1.03. The boundary itself was marked by bending axons: a few axons in the cerebral cortex turned sharply (∼90°) into an L-like shape as they entered the subjacent WM. These axons are highlighted in red in Fig. 5C. We observed two axonal populations with different orientations, one running left–right (Fig. 5E–G, orange) and the other anterior–posterior (Fig. 5E–G, teal). This sample consisted of a stack of alternating laminae from these two populations (Fig. 5E). The two populations crossed at ∼78°, forming the same grid-like crossing seen in other complex fiber regions, which is clearest in the top view of the sample (Fig. 5G). Within each population, orientation dispersion was small (ODI = 0.05), and anisotropy was high (DA = 0.76 and 0.92).

Cells and blood vessels also exhibited distinct morphological and density profiles between the cortex and WM (Fig. H–J). Cells occupied a larger fraction of the cortex than of the WM (12.3% vs 7.4%). Fig. 5H shows a 3D reconstruction of all segmented cells colored by volume. To test whether cell size differed between the two compartments, we isolated over 100 individual cells from each. Individual cells in the cortex tended to have a slightly larger soma size (median diameter 8.0 µm, IQR 7.1–9.2 µm, n = 145) than those located in the subjacent WM (6.3 µm, IQR 5.5–7.5 µm, n = 166; Fig. 5J).

As with cells, vascular volume fraction was higher in the cortex (5.3%) than in the WM (1.7%). Notably, vessel morphology also differed (Fig. 5I, J). Blood vessels in the WM were relatively larger, with a median diameter of 5.9 µm (IQR 5.6–8.4 µm, n = 7). However, cortical vessel branches had a smaller diameter (median 4.5 µm; IQR 3.9–5.0 µm, n = 34; Fig. 5J). In 3D, vessels within the cerebral cortex formed a densely branching network, whereas WM vessels appeared as straight, sparsely branching segments (Fig. 5H) resembling those observed in other WM regions (Fig. 4A).

## Discussion

Using high-resolution 3D XNH imaging of intact samples from different regions of the monkey brain and dense segmentation of microstructures within, we reveal a level of WM organization that goes well beyond its conventional view as a collection of axonal pathways. We demonstrated that axons, cells, and blood vessels have a distinct yet interconnected spatial organization, giving rise to microstructural motifs observed across anatomically and functionally different regions. This implies that WM has organizing principles of its own, similar to the cerebral cortex, whose laminar and columnar organization has been long established since the pioneering work of Ramón y Cajal and Mountcastle^16,39^. Nevertheless, the organization we observe in WM differs from that of the cortex. The relationships among axons, cells, and vessels may have functional importance as we consider in the following.

The most prominent feature of this organization was the presence of axonal laminae, defined as sheets of axons sharing a similar direction. How adjacent laminae are organized with respect to each other determines the fiber architecture of that region. Callosal laminae run largely parallel to each other with narrow interlaminar spaces, forming a homogeneous, bundle-like fiber architecture. We previously found with structure-tensor analysis^36^ that the angle between adjacent callosal laminae often remains smaller than 35°. Given that adjacent laminae can be distinguished by differences in orientation or interlaminar space, they were difficult to resolve in our callosal samples where these differences were subtle. However, higher DA values still indicated a laminar organization of axons within our callosal samples. In regions with a more complex fiber architecture, larger interlaminar spaces allowed us to better delineate stacks of parallel laminae (Fig. S5A, C). These spaces were occupied either by cells and blood vessels (e.g., the centrum semiovale; Fig. S5C) or by axons from crossing laminae (e.g., the U-fibers and WM–cortex sample; Figs. S5B and 5E). Laminae of different orientations often intersect at steep angles (∼80°), and their axons cross in a grid-like manner (Figs. 2D, 5G and S5B), leading to more heterogeneous fiber architecture. Thus, the fiber architecture of different regions seems to arise not from different organizational motifs but from different arrangements of the common laminar motif; such arrangements may reflect different wiring strategies among regions, with coherent bundles suited to long-range transmission and crossing regions letting several fiber systems share the same tissue. The laminar organization of WM axons and their grid-like crossing have been inferred at coarser scales with structure-tensor analysis^36^, as well as along major WM pathways with diffusion MRI^40,41^. Here we resolve it at the level of individual axons (i.e., the microscopic scale) and show grid-like crossing axons in 3D across different WM regions.

Axonal trajectories and diameters revealed additional features related to axonal organization. Axons were mostly straight within their laminae, particularly in the corpus callosum, where laminae ran in parallel. The amplitude of axonal deviation from the straight line (Fig. 2F) was relatively small at the scale of cell bodies and vessel diameter, consistent with our previous observations^19^. In complex crossing-fiber regions, axons frequently follow smooth arcs as they pass through laminae of different orientations, resulting in slightly greater deviation in axonal trajectory. We also noted sharp L-shaped axonal bends in crossing regions (Fig. 2D, E), though they were rare. Likewise, axons traversing the W-cortex boundary exhibited an L-shaped trajectory (Fig. 5C). Axons of different calibers also showed a characteristic spatial organization. Large-diameter axons were interspersed among the more numerous smaller-diameter axons, and this spacing increased with diameter (Fig. 2I). This is consistent with the ADDs obtained from the callosal EM of an age-matched monkey (Fig. S6B) and aligns with prior ultrastructural studies, where large-diameter axons form only a small fraction of the ADD (i.e., ADD tail)^20,23,24^. Such large axons are relatively rare because of their higher metabolic cost, yet they enable fast communication^42^. Because these axons are sparse and separated by smaller-caliber axons, they are typically sparsely sampled on a large spatial grid, and therefore they risk being underrepresented in small EM FOVs. The large 3D FOV offered by XNH enabled us to characterize these large axons in 3D, regardless of orientation, even in complex crossing-fiber regions where some axonal cross-sections are oblique and therefore cannot be reliably quantified with 2D imaging.

We further showed that cellular organization mirrors that of axons. The cells formed anisotropic, chain-like *“pearl-on-a-string”* clusters adjacent to axons, a motif that was most evident in the corpus callosum. However, clusters became less anisotropic where axonal laminae crossed, and fiber architecture became less anisotropic. This suggests that cluster shape conforms to the local axonal arrangement, as expected if cells align with axons. The chain-like motif observed here resembles the *“glial framework”* long described in classical 2D histology^27,43,44^ whose orientation has been used later to infer fiber direction from stained sections^34^. Consistent with our findings, Schurr and Mezer^34^ reported that the glial framework loses its coherency in crossing fiber regions, such as the centrum semiovale, which may explain why glial-orientation-based fiber mapping methods perform best in coherent WM and become less reliable where axons cross. Because XNH resolves both cells and axons within the same 3D volume, we can directly examine what earlier studies could only infer indirectly. Suzuki and Raisman^27^ showed in rat fimbria that interfascicular oligodendrocytes make up most of the cells in these chains, with a few astrocytes and microglia also present; each chain was approximately 60 µm long and spaced roughly 15 µm apart from the adjacent chain. Our XNH-derived 3D analysis revealed comparable spacing between adjacent clusters (∼15–20 µm) but different cluster lengths, which may reflect differences in species, brain region, or the 2D versus 3D imaging used here. If these chains consist primarily of oligodendrocytes^27^, the way cluster shape follows the axonal orientation may support myelination. A single oligodendrocyte can generate up to 40 myelin segments on multiple axons^45^, and each axon is in turn myelinated by multiple oligodendrocytes along its length. The chain-like arrangement of cells in parallel fiber regions and the more isotropic cluster morphology at crossing fibers may therefore help cells reach the axonal segments they myelinate more efficiently. Other glial cells within the chains, including astrocytes and microglia, can benefit similarly, as they also make direct contact with axons^6^. We further showed that alignment between cells and axons exists at the level of single cells, corroborating findings from a recent study showing that alignment between cell bodies and axons is a shared feature of WM glia^35^.

Cell organization is also closely associated with vessels. The perivascular cell bodies were situated in rows along the vessel surface and aligned with nearby axons, forming a wedge-shaped configuration (Fig. 3F). Similar motifs can be recognized in the H01 human cortex EM dataset, where oligodendrocyte clusters were located preferentially along vascular surfaces and extended along axons (Fig. S5D in Shapson-Coe *et al.*^31^) and also in histological images of the rat fimbria, where rows of glial cells intersect perivascular clusters aligned along vessels (Fig. 2D in Suzuki and Raisman^27^). However, these studies did not systematically examine their spatial organization. Such a dual-axis arrangement of perivascular cells may suggest that they may link axons and vessels, thereby facilitating interactions between them. Whether these relationships have functional significance for the oligovascular/neurovascular unit, blood–brain barrier, or glymphatic system remains an open question that necessitates further investigation and lies beyond the scope of this study.

Vessels appeared to be organized by their proximity to axons and cells rather than by orientation. Some vessel branches aligned with nearby axons (Fig. 4C), but in general we found no consistent alignment of vessels with axons, in line with recent MRI studies reporting that vessels within a voxel are not necessarily aligned with axons^46^. Instead, vessels branched in many directions (Fig. 4A), an arrangement likely to favor uniform tissue perfusion, which a completely axon-aligned organization would not necessarily provide. The majority of axons and cells (80%) are located within ∼60 µm of a vessel (Fig. 4E, F), in agreement with similar measurements in the human cortex (Fig. S5C in Shapson-Coe *et al.*^31^) and lies well within the effective diffusion range of oxygen in tissue (<100 µm)^47^. However, our XNH FOVs capture only small portions of the vascular network known to exist within the brain WM. The blood vessels we imaged were mostly smaller than ∼15 µm in diameter (Fig. 4B) and thus include only WM capillaries^30^. We are unable to determine whether larger vessels (e.g., penetrating arterioles and ascending venules) have similar organizational principles or how they are arranged in general.

Altogether, this study offers a holistic view of WM. In addition to new neuroanatomical insights into 3D morphology and WM organization, the close organizational interplay observed between axons, cells, and vessels may imply that WM is more than passive wiring and may actively contribute to information processing, for example, by shaping conduction timing (e.g., through axon caliber, myelination, and laminar arrangement) and metabolic supply^48^. Although our measurements are confined to the XNH FOVs, the recurrence of the same microstructural motifs across regions suggests that this organization may extend to larger parts of the brain. Such an organization may also help explain why demyelination, vascular injury, and axonal degeneration often coexist in neurological disorders and injuries^3,8,9^. Understanding where damage originates and how it propagates may therefore require a unified view of how these components are organized, and the healthy architecture described here offers a first reference against which disease-related changes can be measured.

Our findings further bear on methods that aim to infer WM organization from local fiber orientations, such as dMRI tractography^48^, polarized light imaging^49^ and scattered light-sheet microscopy^50^. These techniques attempt to estimate fiber orientation from a voxel- or window-averaged signal rather than resolving individual axons and usually use symmetric representations of orientation, such as FODs. Thus, they cannot distinguish the L-shaped turns of axons observed here (Figs. 2D and 5C) from complex crossing-fiber regions. Even techniques using asymmetric FODs will still confuse the L-shaped with T-shaped configurations, leading to false-positive connections in tractography^51^. With a large FOV approaching the size of a single MRI voxel, XNH reveals a laminar motif within WM that could constrain such reconstructions. As we recently showed^52^, our study could also inform more realistic numerical phantoms to test how tissue features shape the diffusion signal and to further benchmark dMRI models and tractography^53^.

### Limitations

This study has its own limitations. First, our samples come from a single monkey brain, with only one sample per region. Second, our analysis was limited to structures captured and reliably resolved in our XNH volumes. Small-diameter axons < 1 μm, cellular processes, and myelin were excluded. These structures occupy only a few voxels in our XNH volumes and were therefore subject to partial volume effects, which could bias the quantifications. Those segmented structures affected by insufficient staining were likewise excluded from quantifications.

## Materials and Methods

### Animal subjects

Three perfusion-fixed normal vervet monkey brains (Chlorocebus aethiops) were included in the experiments courtesy of the Montreal Monkey Brain Bank^54^ and were procured from the Behavioral Sciences Foundation, St. Kitts. Subjects were group-housed in enriched social environments, fed Harlan Teklad 20% primate chow and fresh local produce, and provided water ad libitum^54^. At about 32 months of age, subjects were deeply anesthetized (10mg/kg ketamine hydrochloride, intramuscular; 25mg/kg sodium pentobarbital, intravenous) and underwent a transcardial perfusion with phosphate-buffered saline (PBS, pH = 7.4) followed by either a 4% paraformaldehyde or mixed paraformaldehyde/glutaraldehyde solution. One brain sampled for XNH experiments was perfusion-fixed in 4% paraformaldehyde, excised, and then post-fixed for at least 3 weeks in a weaker paraformaldehyde solution. Another brain used for EM was perfused with PBS, followed by 1.5 L of mixed aldehyde solution (1.25% paraformaldehyde and 1.25% glutaraldehyde in PBS). The animal was then perfused with a 2.5% paraformaldehyde/2.5% glutaraldehyde solution in PBS. The brain was removed from the skull and post-fixed overnight in 1.25% paraformaldehyde and 1.25% glutaraldehyde^55^. All procedures on live animals were approved by the Behavioral Sciences Foundation Animal Care and Use Committee under the auspices of the Canadian Council on Animal Care.

### Electron microscopy

The brain used for EM was hemisected in the mid-sagittal plane to expose the full anteroposterior extent of the corpus callosum (Fig. S6A). Before sampling, a glass slide was placed on top of the hemisphere, and the corpus callosum topography was traced on the slide in triplicate with a fine-tip marker. The surface area of the corpus callosum was then determined using the MicroBrightField Imaging system. A transfer pipette, dipped in tissue-marking dye (Cancer Diagnostics), was used to plot the excisions and identify the mid-sagittal region of the corpus callosum; a scalpel was then used to free the marked blocks for sectioning. As shown in Fig. S6A, a total of ten blocks of corpus callosum were excised from the mid-sagittal region using a transfer pipette spanning the entire extent of the corpus callosum^55^. The internal circumference of the transfer pipette matched the size of the 200-mesh Gilder grids used in this study, allowing up to ten non-overlapping grids to be obtained from the vervet corpus callosum. The tissue blocks were embedded, sectioned, and imaged at the Facility for Electron Microscopy Research at McGill University. Briefly, the tissue blocks were dehydrated in graded alcohols and propylene oxide, then infiltrated and embedded with EPON (EMBed-812 Embedding Kit; Electron Microscopy Sciences, Hatfield, PA). Embedded tissue was sectioned at 100 nm on an ultramicrotome using a diamond knife, with tissue-marking dye identifying the mid-sagittal end of the block. Sections were placed on 200-mesh Gilder grids with a pitch of 125 µm, a hole size of 90 µm, and a bar size of 35 µm. Systematic sampling of the corpus callosum was performed using images generated from an FEI Tecnai G2 F20 200kV Cryo-S/TEM with a Gatan Ultrascan 4000 × 4000 CCD Camera System at 8200× magnification. The upper-right corner of every second square in every second row was taken for design-based stereology.

### Synchrotron XNH imaging

Information regarding sample preparation and imaging is already available in^19,36^. The brain intended for XNH experiments^56^ was sagittally sectioned, and 1-mm-diameter cylindrical biopsy samples were harvested from six different locations in the brain (Fig. S2). The samples were then fixed in 2.5% glutaraldehyde for 24 hr, stained by immersion in 0.5% osmium tetroxide (OsO_4_), and embedded in Epon resin (except for the V1 cortex sample, which was embedded in paraffin). We then trimmed the embedded samples into 1 × 1 × 4 mm^3^ blocks and imaged them at the ID16A beamline of the ESRF using XNH with a nanofocused X-ray beam at 17 keV. During data acquisition, each sample was rotated by 180°, and four propagation distances were used to acquire projections. Each XNH scan consisted of 1800 projections acquired with an exposure time of 0.22 s. The whole acquisition time for each scan was ∼4 hr. Data processing included projection alignment, phase retrieval, and tomographic reconstruction, resulting in XNH volumes with dimensions of 2048 × 2048 × 2048 voxels, and an isotropic voxel size of either 75 nm (genu, splenium, U-fibers) or 100 nm (midbody, semiovale, and WM–cortex). For data analysis, all XNH volumes were downsampled by a factor of five. This was achieved by extracting every 5^th^ slice, followed by cubic interpolation and Gaussian smoothing with a kernel width of 5 pixels implemented slice-wise^19^. From each region, we collected three to four XNH scans and stitched them to generate larger XNH volumes with extended FOVs, as shown in Fig.1 and S1. Only one XNH volume was available for the sample obtained from the V1 cortex at ESRF (Fig.1C). However, this sample was scanned beforehand at the nano-CT endstation (GINIX) of the P10/PETRA III beamline at DESY (Fig. 1B), following the same imaging protocol given in^36^. Briefly, the sample was exposed at 13.8 keV and rotated 180° to acquire tomographic data. For each scan, 1000 projections with an exposure time of 20 ms per projection were acquired, and an in-house Bronnikov-aided correction-based algorithm was used for phase retrieval^59^. As shown in Fig. 1B, two volumes were acquired at DESY with an isotropic voxel size of 550 nm. The FOV dimensions were 990 × 990 × 534 μm³ and 990 × 990 × 644 μm³ for the DESY images.

### Microstructural segmentation of XNH volumes

We trained a 3D U-Net using an expert-in-the-loop strategy for the semantic segmentation of WM microstructures. A detailed description of the network architecture and training procedure is provided in^37^. The model was trained to segment axons, cells, vessels, myelin, and vacuoles. We did not quantify myelin for the reasons mentioned in the limitations. To ensure segmentation reliability and correct potential inaccuracies arising from tissue preparation, imaging artifacts, or model prediction errors, all segmentations underwent several rounds of proofreading by an expert. The expert (<u>M.AM</u>) reviewed all segmented XNH volumes slice by slice, one class at a time. Manual refinements were applied in ITK-SNAP^57^ where needed. Residual noise (i.e., False positives) in the segmentations was further reduced through size filtering and morphological operations implemented in MATLAB R2023 and Python 3.10.10. Thresholding criteria for size-filtering were tailored to each microstructural class. We did not apply size-filtering to blood vessels, given their low density, reliable segmentation, and ease of manual refinement. For cells and vacuoles, after proofreading, we first applied connected component analysis (connectivity = 26) to isolate each component and perform instance-wise segmentation. We further excluded segmented cells smaller than 100 µm³ and vacuoles smaller than 50 µm³, respectively. For instance-wise segmentation of axons, we performed connected component analysis (connectivity = 6). Axonal segments with fewer than 100 voxels or lengths shorter than 20 µm were left out from quantification. The instance-wise axonal segmentation was reviewed again by the expert (<u>M.AM</u>) and manually corrected.

### Morphological characterization of individual axons

To study the cross-sectional geometry of axons in 3D, we used the same method described in^19^. Briefly, we first extracted axonal centerlines via skeletonization in MATLAB. The metrics of interest (i.e., diameter and eccentricity) were then measured on cross-sectional planes that were perpendicular to the axonal skeleton at each sampling point. Sampling intervals were set to 375– 500 nm, equal to the voxel size of each sample. At each sampling point, we defined diameter as the diameter of a circle with an area equal to that of the axon’s cross-section^19,37^. We computed eccentricity using MATLAB’s regionprops function, treating the axon as an ellipse with the same second central moments as the axonal cross-section. The measured diameters along the axonal length were pooled to plot ADD histograms in Fig. 2G. We assessed mean ADs for individual axons by averaging along-axonal diameters (Fig. 2H). We used the CoV of the diameters to quantify along-axonal diameter variation, defined as *CoV* = *SD of AD*/*mean AD*. Tortuosity (Fig. 2F) was defined as the ratio of the axonal centerline length to the length of the straight line connecting the two endpoints of the axon (chord length). Tortuosity values range between [1,∞), with a value of 1 corresponding to a perfectly straight trajectory. While tortuosity captures the cumulative degree of bending or undulation along an axon, it does not distinguish whether the observed curvature arises from a single large bend or multiple low-amplitude deviations along the axonal trajectory. To quantify the amplitude of trajectory deviation, we calculated the maximum perpendicular deviation from the straight line connecting the axon’s two endpoints, reported in micrometers (Fig. 2F).

### Vessel diameter

To quantify blood vessel diameter (Fig. 4B), we manually isolated each branch at the bifurcation points^37^. For each branch, we then assessed the mean diameter using the same method described above as for axonal mean AD.

### Morphological characterization of spherical structures (cells and vacuoles)

For cells and vacuoles (Tables S1 and 3), we quantified size, roundness, and elongation. Size was described by volume (number of voxels per object × voxel volume, µm³), equivalent diameter (diameter of a sphere with the same volume, µm), and surface area (µm²), which was estimated by constructing a 3D surface mesh of each object, summing the areas of its triangular facets and scaling the result by the squared voxel size. Roundness was described by sphericity, computed for each object as the ratio of the surface area of a sphere with the same volume to the object’s actual surface area. Sphericity values lie in (0, 1], where 1 corresponds to a perfect sphere and lower values indicate more elongated or irregular shapes. Because cells and vacuoles deviated from a perfect sphere, we further characterized their shape elongation using principal component analysis (PCA) of their voxel coordinates, yielding three orthogonal principal axes whose lengths, *PAL* _1_≥ *PAL* _2_≥ *PAL* _3_ (µm), are those of the ellipsoid with the same second moments as the object. *PALs* were computed with regionprops3 in MATLAB. The elongation ratio was defined as 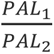 (range [1, ∞), with 1 for equal axes), and the eccentricity as 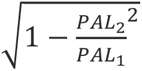 and range [0, 1), which is 0 when *PAL*_1_ = *PAL*_2_ and approaches 1 as *PAL*_2_ becomes small relative to *PAL*_1_. Finally, the shape anisotropy was assessed in 3D by fractional anisotropy (*FA*)^19,36^ as *FA* = √(3/2) · √(*Σ*(*λi* − λ̅)² / *Σλi*²), where *λ*_1_ − *λ*_3_are the eigenvalues of the covariance matrix of the voxel coordinates, and λ̅ is their mean. *FA* values lie in [0, 1), where 1 corresponds to a perfectly isotropic object and values closer to 0 indicate greater anisotropy.

### Classification of cells

Cells in direct contact with a vessel (minimum distance to the vessel surface of 0 µm) were classified as perivascular. We manually extracted over 200 single cells from each region to study single-cell morphology. To characterize the chain-like clusters (glial rows), we first excluded perivascular cells and previously extracted single cells. We then filtered the remaining small objects by size. Objects larger than two times the median volume of single cells were classified as cell clusters with at least two cells.

### Distance between microstructures

We computed the minimum surface-to-surface distance (µm) from each axon to cells and to vessels by applying a Euclidean distance transform to the cell mask and the vessel mask, respectively. For each axon, we then took the minimum distance over all its voxels (Fig. 4E). Cell-to-vessel distances were computed in the same way (Fig. 4F). Cell-to-cell distances were instead measured center-to-center (Figs. 3C and S7B), from each cell to its nearest neighbor, to allow comparison with previous studies^27^.

### Spacing between axons of similar diameter

Each axon was assigned to bins of <2, 2–3, 3–4, 4–5, 5–6 and 6–7 µm based on its mean AD. We then randomly selected 300 surface points for each axon. This was done to reduce computational cost. For each sampled voxel, the distance to the nearest surface voxel of any other axon within the same bin was calculated, resulting in (300 × (*N* − 1) candidates, where *N* is the number of axons in that bin and region). For each axon, we used the minimum of these distances as axonal spacing. Distances were reported as mean ± SD across axons in each bin and shown in Fig. 2I.

### Orientation and angular deviation

The principal direction of each segmented axon was obtained by PCA of its voxel coordinates. We took the first principal component as the axon’s main direction, as in^19^. The mean direction of each sample was computed as the principal eigenvector of the orientation tensor formed from all individual axon directions. The axonal inclination angle (Fig. 2C) was defined as the acute angle *arccos*(|*d*₁ · *d*₂|), between each axon’s principal direction (*d*₁) and the mean bundle direction of the sample (*d*₂). We applied the same approach to compute the angular deviation of cells and vessels from the axonal direction. The principal axis of each cell cluster was obtained by PCA, and its orientation was compared with that of the nearest 15 axons (Fig. 3E). The same was done to calculate the soma alignment with axons (Fig. 3H). For blood vessels, however, we first isolated individual branches between successive bifurcation points, then compared each branch’s principal direction with the dominant axonal direction (i.e., mean bundle direction) within the sample (Fig. 4C).

### Nissl-stained brain analysis

We analyzed 128 coronal Nissl-stained sections from an adult vervet monkey brain (BrainMaps dataset 42, AGM1). Sections were 40 µm thick and digitized at 0.46 µm/pixel. Using a modified BrainMaps MATLAB package, we generated maps for each section in 256 × 256-pixel tiles (approximately 118 × 118 µm) and restricted quantitative interpretation to WM. Within each tile, we inverted and squared grayscale intensities (*I*′ = (*Imax* − *I*)²) to enhance contrast between stained nuclei and the background. We then applied Otsu’s threshold and identified stained objects using connected component analysis (connectivity = 8). We counted each object with circularity >0.80 (*C* = 4*π* · *A*/*P*², where *A* is the profile area and *P* its perimeter) as one putative nucleus and used the mean area of these profiles (Ā) as the tile’s nuclear size estimate. To account for potentially merged nuclei, we divided the combined area of profiles with circularity <0.80 (*S*) by the mean area of the circular profiles, added the result to the count of circular profiles (*n*), and rounded down (*N* = ⌊*n* + *S*/Ā⌋). Tiles with three or fewer detected profiles received zero for both measures. The resulting maps represent the mean 2D nuclear profile area and estimated nuclei per tile. We interpreted the latter as a relative density measure without correction for section thickness. The diameter of the cell nuclei was then estimated from the diameter of a circle with the same area as the segmented cell (*d* = 2√(*A*/*π*); Fig. S8B).

### Electron microscopy analysis

The total axonal population of the corpus callosum on EM images was estimated using the optical fractionator method. The embedded scale bar from the images was used to calibrate the system. Each image served as a dissector measuring 10.94 × 11 µm, and axons were counted in the MicroBrightField StereoInvestigator program (Williston, Vermont, USA). Images were taken from the upper right-hand corner of every other grid and every other row, with a 250 µm distance between each image. The total estimation of axonal counts (*N*) was calculated as *N* = *ssf*. *asf*. *tsf*. ∑*Q*^−^. The image size (dissector), distance between images, and grid size relative to overall corpus callosum size were used to determine the area sample fraction (*asf*). Because each section was sampled and the analysis did not account for the z-plane, both the section-sampling fraction (*ssf*) and thickness-sampling fraction (*tsf*) were held constant at 1. The ∑*Q*^−^ is the total number of objects of interest counted. The average coefficient of error (*CE*) for the total number of axons was determined to assess measurement reliability and was 0.052. Axonal diameter was measured with the MicroBrightField image analysis system using the Nucleator program^58^ with a total of 48,622 axons being measured (Fig. S6). The average diameter and surface area of the axons were determined as *d* = 2*r* = 2*l̄* and *a* = *π* · *l̅*²̅, where r is the axon radius and l is the line length proportional to the object’s area. The same images used for population estimation were also used to determine axonal size, with the inclusion criterion that the entire axon had to fall within the image frame. A centrally located point was placed within each included axon, and the nucleator program randomly superimposed three lines intersecting the central point, yielding six intersections with the axon or myelin. The average distance from the central point to the axon intersection was used to estimate the average axon radius.

## Acknowledgements

The authors thank Susanne Sørensen for her assistance with the tissue preparation. We acknowledge DESY (Hamburg, Germany), a member of the Helmholtz Association HGF, for the provision of experimental facilities. We thank Prof. Tim Salditt and Mareike Töpperwien for assistance in using the GINIX setup at P10 under proposal number I-20170269 EC, from which part of the data is used in the current study. We also acknowledge ESRF for providing synchrotron radiation facilities under proposal number LS2702 and Peter Cloetens for assistance in using beamline ID16A.

## Data availability

The XNH dataset from splenium and centrum semiovale, and the corresponding segmentation of axons, cells, vessels, and vacuoles from both regions, are already publicly available at https://zenodo.org/records/23722083. The remaining data will be publicly available upon publication of the paper.

## Authors contributions

M.AM.: Conceptualization, methodology, segmentation, data curation and proofreading, investigation, quantification pipelines, visualization, funding, writing – original draft, and writing – review and editing; M.AN.: Methodology, data acquisition, sample preparation, visualization, and writing – review and editing. A.P.: Methodology (XNH data acquisition) and writing – review and editing; M.P., M.W.B., C.D., H.M.K.: Methodology and writing – review and editing; T.B.D.: Conceptualization, resources, supervision, funding acquisition, validation, investigation, methodology, project administration, and writing – review and editing. All co-authors reviewed and edited the manuscript and approved the final version.

