## Supplementary files for "Common Principles Shape the 3D Organization of Brain White Matter"

### **Supplementary information for:** Common Principles Shape the 3D Organization of Brain White Matter

Mahsa Amirrashedi **Email:** mahsaa@drcmr.dk,
Tim B. Dyrby **Email:** timd@drcmr.dk


This PDF file includes:
Figures S1 to S9
Tables S1 to S3
Supplementary references

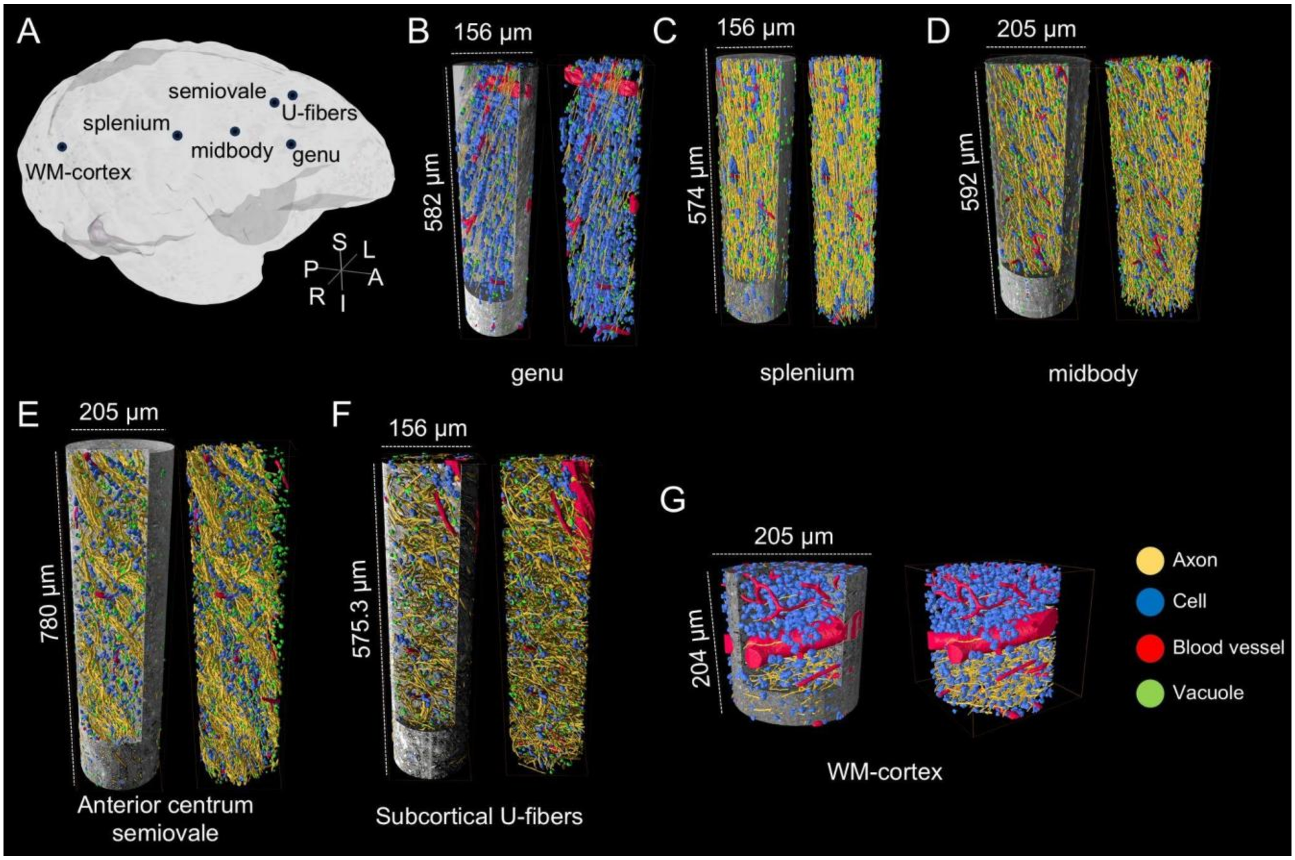


**Figure S1.** 3D XNH dataset acquired from multiple regions of monkey brain white matter (WM) and the corresponding microstructure segmentations. 1-mm diameter biopsy samples were extracted from six distinct brain regions shown in **(A)** and scanned using XNH at an isotropic voxel size of 75–100 nm. These include the corpus callosum genu **(B)**, splenium **(C)**, and midbody **(D)**, as well as the centrum semiovale **(E)**, U-fibers **(F)**, and the WM–cortex **(G)**. We stitched several XNH volumes to generate extended fields of view from different regions (except sample G, for which we had only one XNH volume) and segmented structures within each volume using a deep learning model[1]. Segmented anatomical structures include axons (yellow), cells and cellular clusters (blue), blood vessels (red), and vacuoles (green).

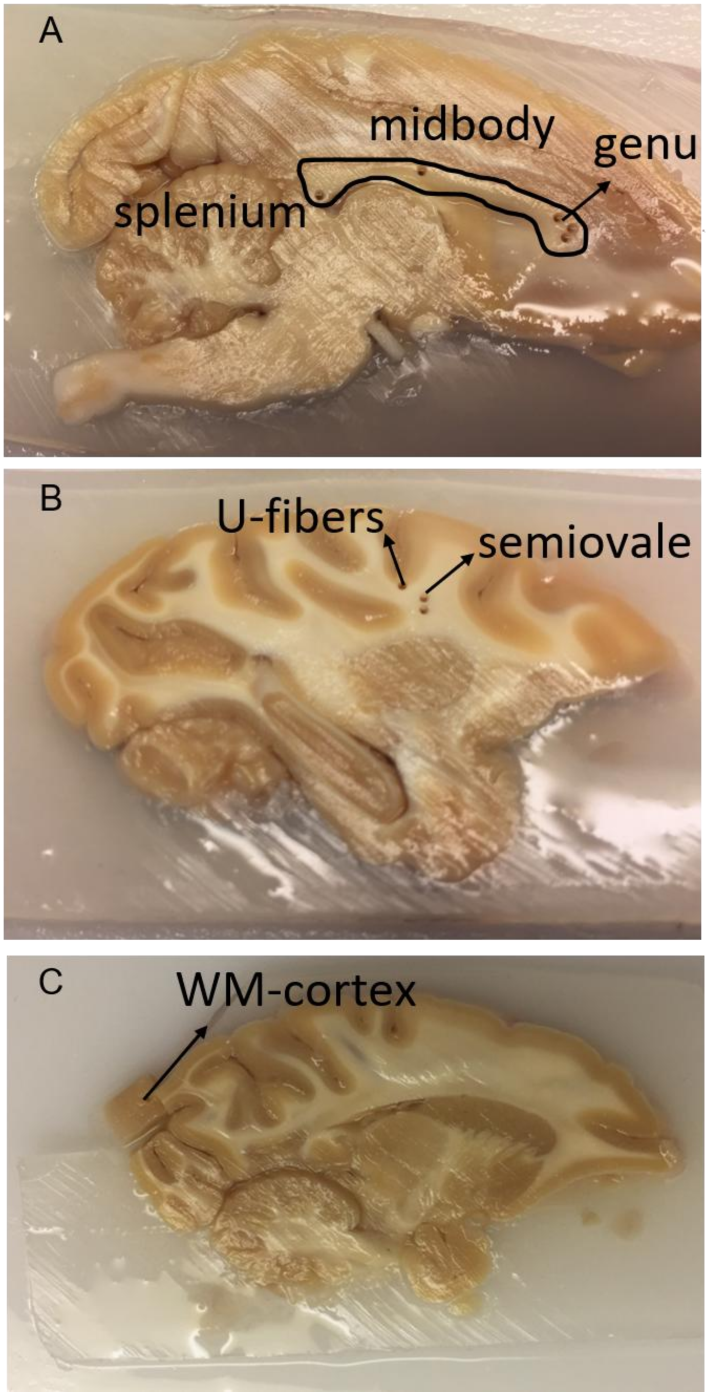


**Figure S2.** Photographs show the locations at which 1mm biopsies were taken in a sagittal slice of the monkey brain: (**A**) corpus callosum, (**B**) U-fibers and anterior centrum semiovale, (**C**) WM-cortex. The exact sampling locations are marked by a hole.

#### Vacuoles

We identified vacuoles as bright, rounded structures (median sphericity 0.80–0.85) in the XNH images, excluding the WM–cortex interface sample, where vacuoles were not found. 3D reconstruction of vacuoles is shown in Fig. S2. Vacuoles occupied 0.4–1.5% of the WM volume. Each vacuole was a homogeneous body (i.e., no visible cellular components inside) with a sharp boundary and a smooth surface. They were found close to axons and were also observed near cell bodies. Their diameter was consistent across regions, with medians of 5.6–6.2 µm (Table S1). They were slightly ellipsoidal rather than perfectly spherical, with elongation ratios of 1.3–1.4 and eccentricities of 0.76–0.84. Morphological characteristics of vacuoles are summarized in Table S1.

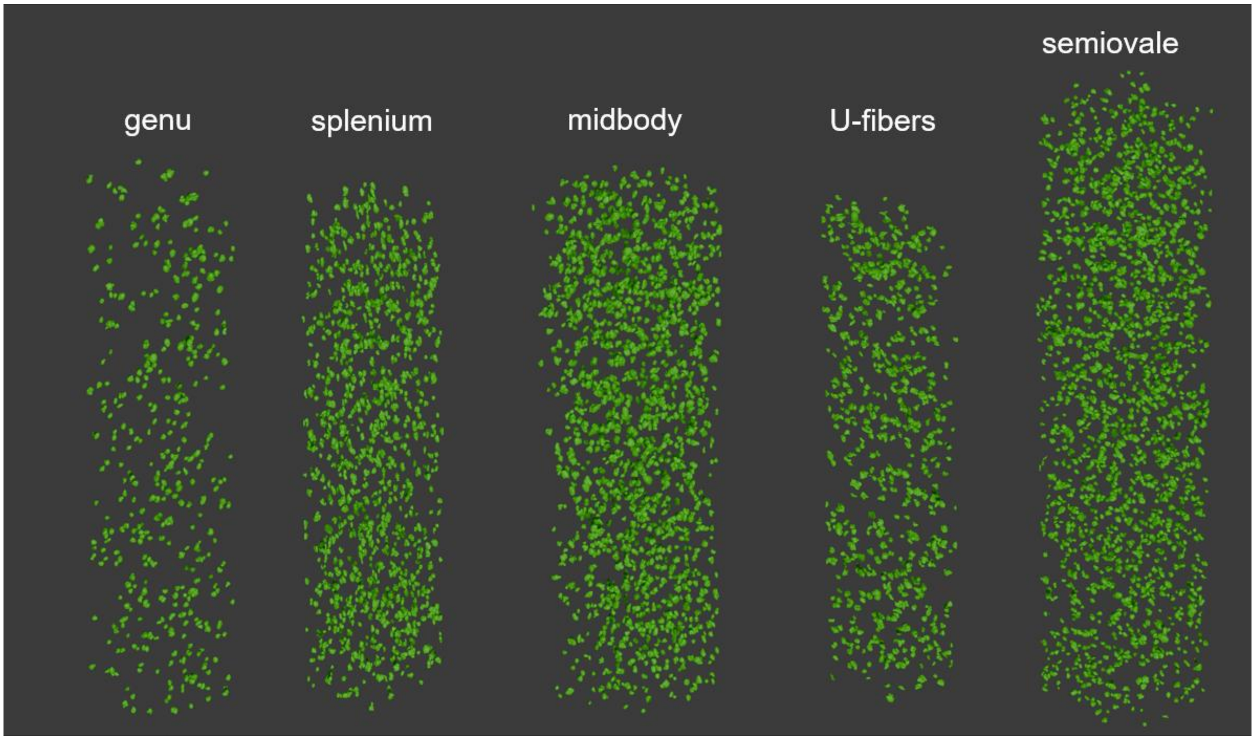


**Figure S3.** 3D reconstruction of vacuoles across different WM samples.

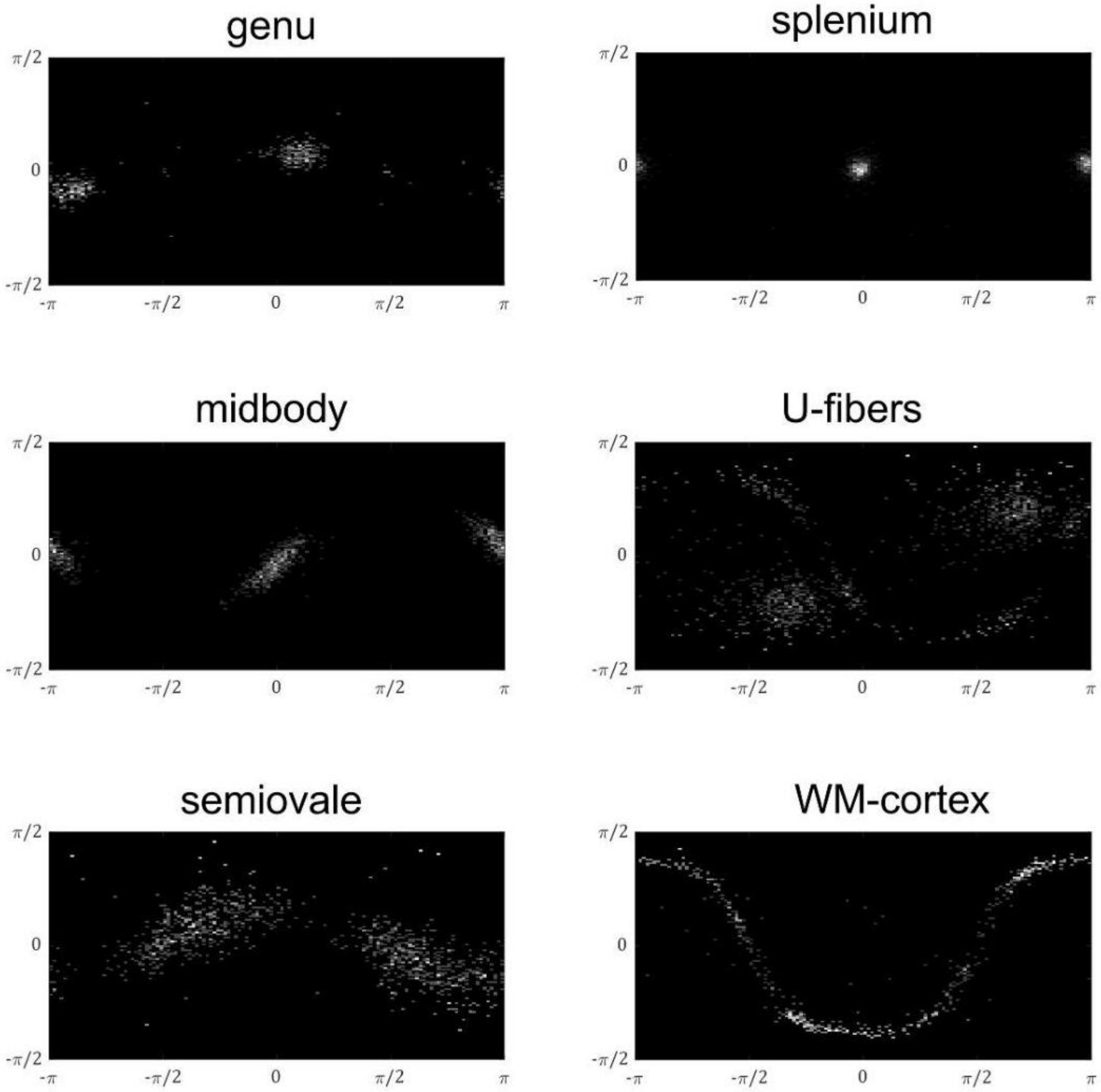



**Figure S4.** Fiber orientation distribution (FOD) of axons for different regions. The orientation of each axon was estimated by principal component analysis (PCA) of each of its voxel coordinates. Each direction vector was included together with its antipode. We converted the resulting vectors to azimuth (x-axis) and elevation (y-axis) and binned them into a normalized 2D histogram ($128 \times 128$) to construct FODs.

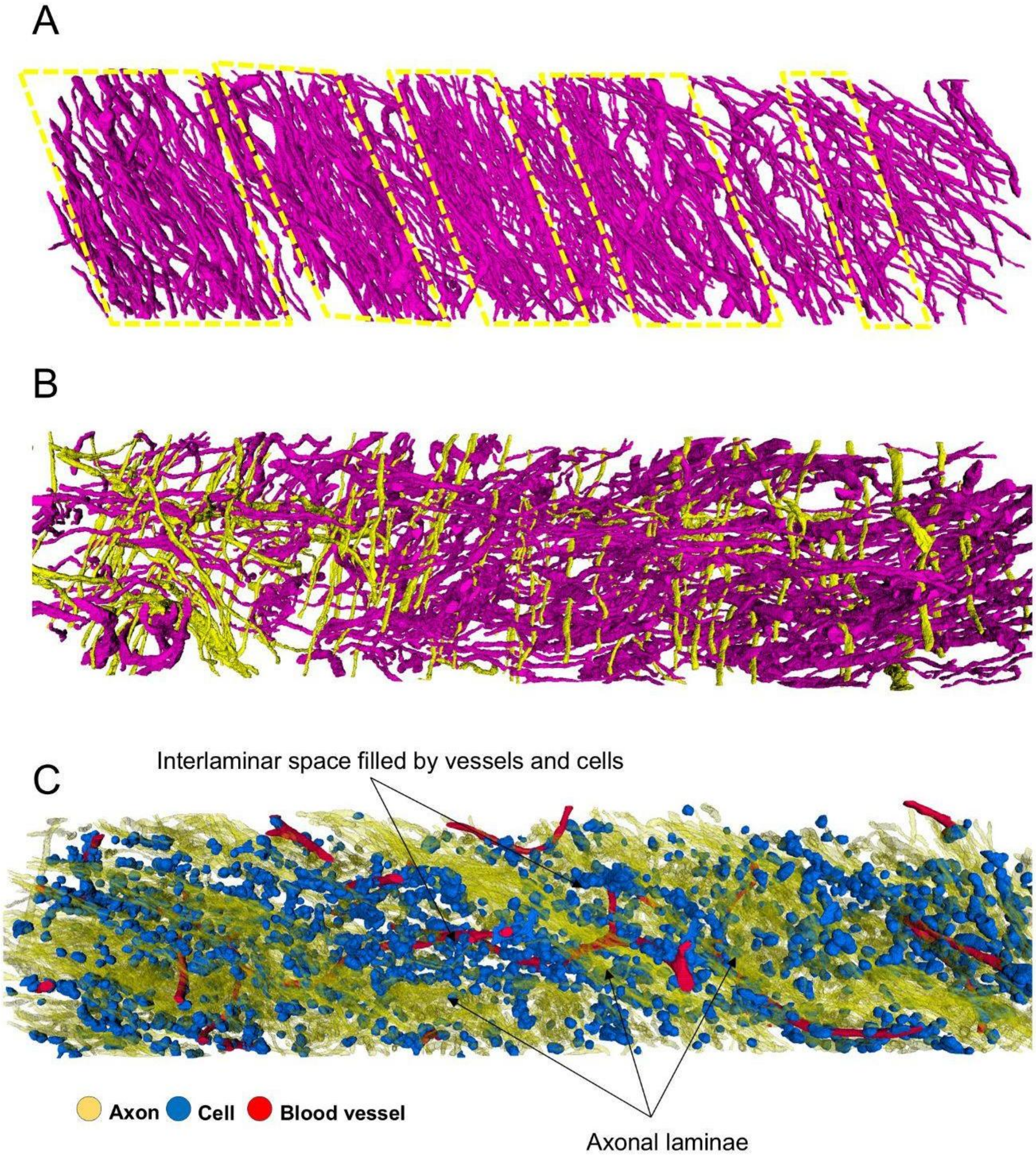



**Figure S5.** Laminar organization of axons and grid-like axonal crossing. **(A)** A stack of parallel laminae is observed in U-fibers. Approximate boundaries for some of these laminae are highlighted by dashed yellow boxes. **(B)** Axons from laminae with different orientations cross, forming a grid-like pattern. **(C)** A stack of parallel laminae in the crossing-fiber region. The space between these laminae is occupied by vessels and cells.

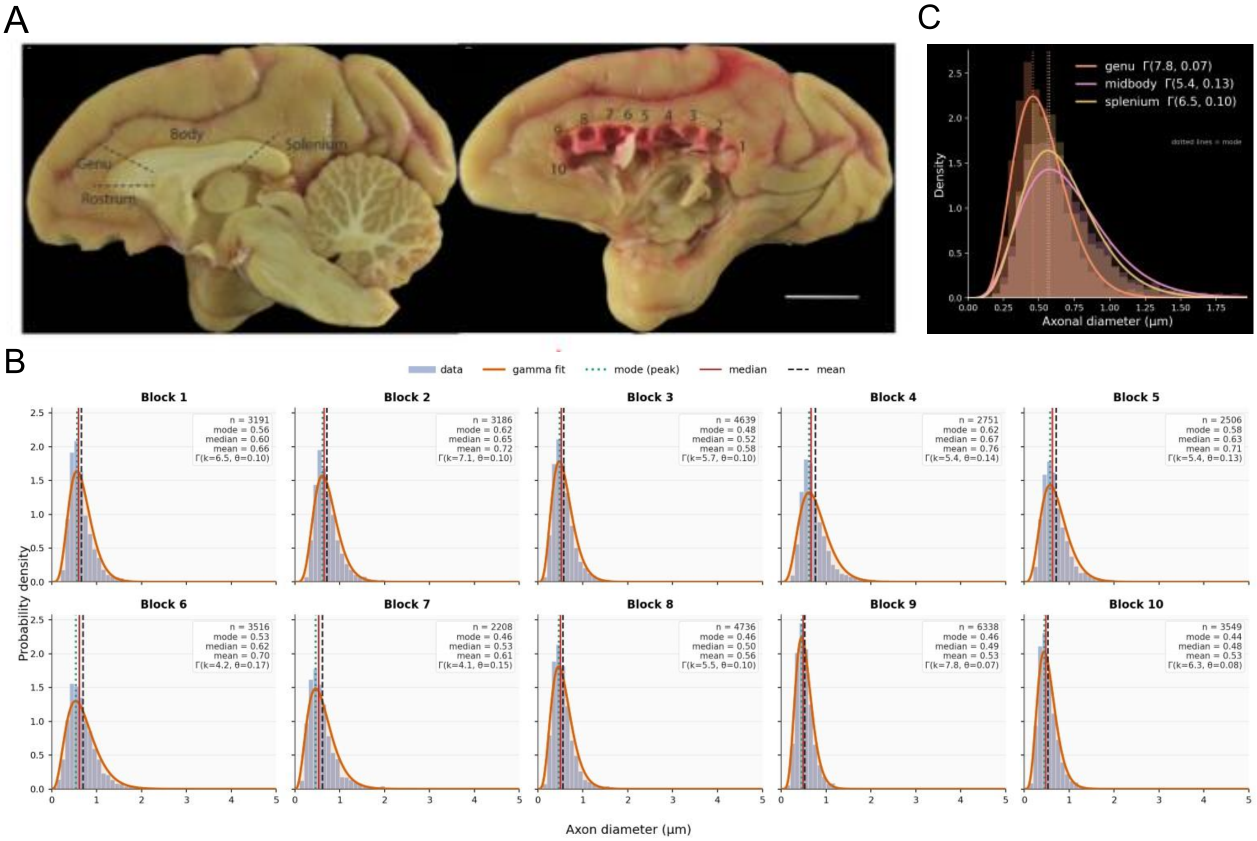


**Figure S6.** EM analysis of age-matched monkey brain. (**A**) sagittal views of the monkey brain with holes showing the sampling locations along the anteroposterior extent of the corpus callosum. (**B**) corresponding ADD along with gamma-Fits. Block 1 is the posterior splenium, which connects mainly the occipital (visual) cortex. Block 2 is the anterior splenium, carrying visual and inferior temporal fibers. Block 3 is the isthmus, which connects the temporal (auditory) and posterior parietal cortex. Blocks 4 and 5 make up the posterior midbody and carry posterior parietal and somatosensory fibers. Block 6 is the anterior midbody, linked mainly to the motor cortex. Block 7 is the anterior (rostral) body, connecting premotor and supplementary motor areas. Block 8 is the transition between the rostral body and the genu and carries dorsolateral prefrontal fibers. Block 9 is the genu, which connects the prefrontal cortex. Block 10 is the rostrum, linking the orbital and ventral prefrontal cortex. **(C)** is the overlay of ADDs for the genu, midbody, and splenium, approximately corresponding to the sampling location of the brain used for XNH experiments and shown in Fig. S2A.

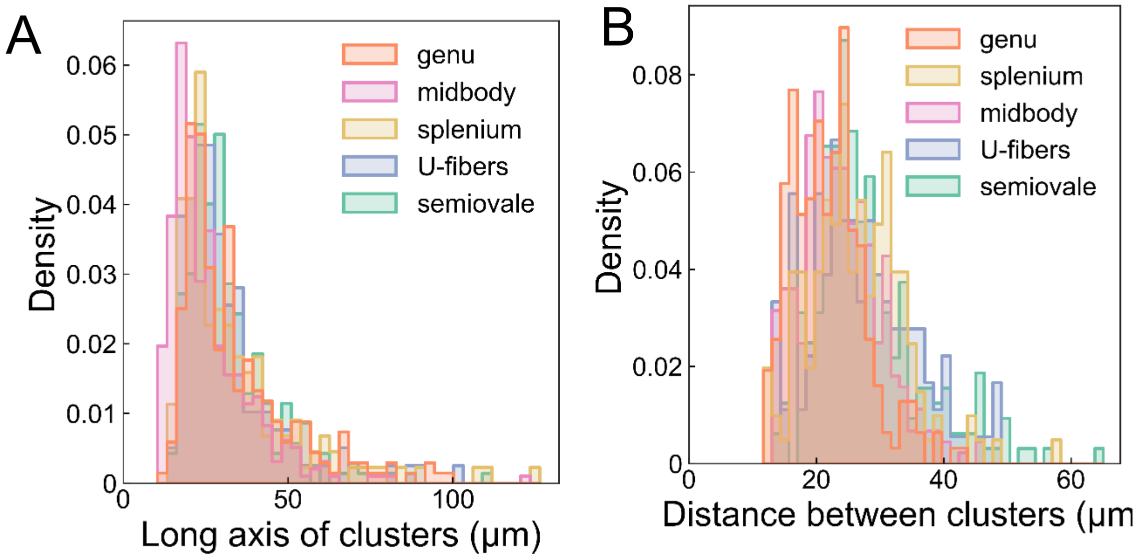


**Figure S7.** The length of chain-like cellular clusters **(A)** and distance between them **(B)**.

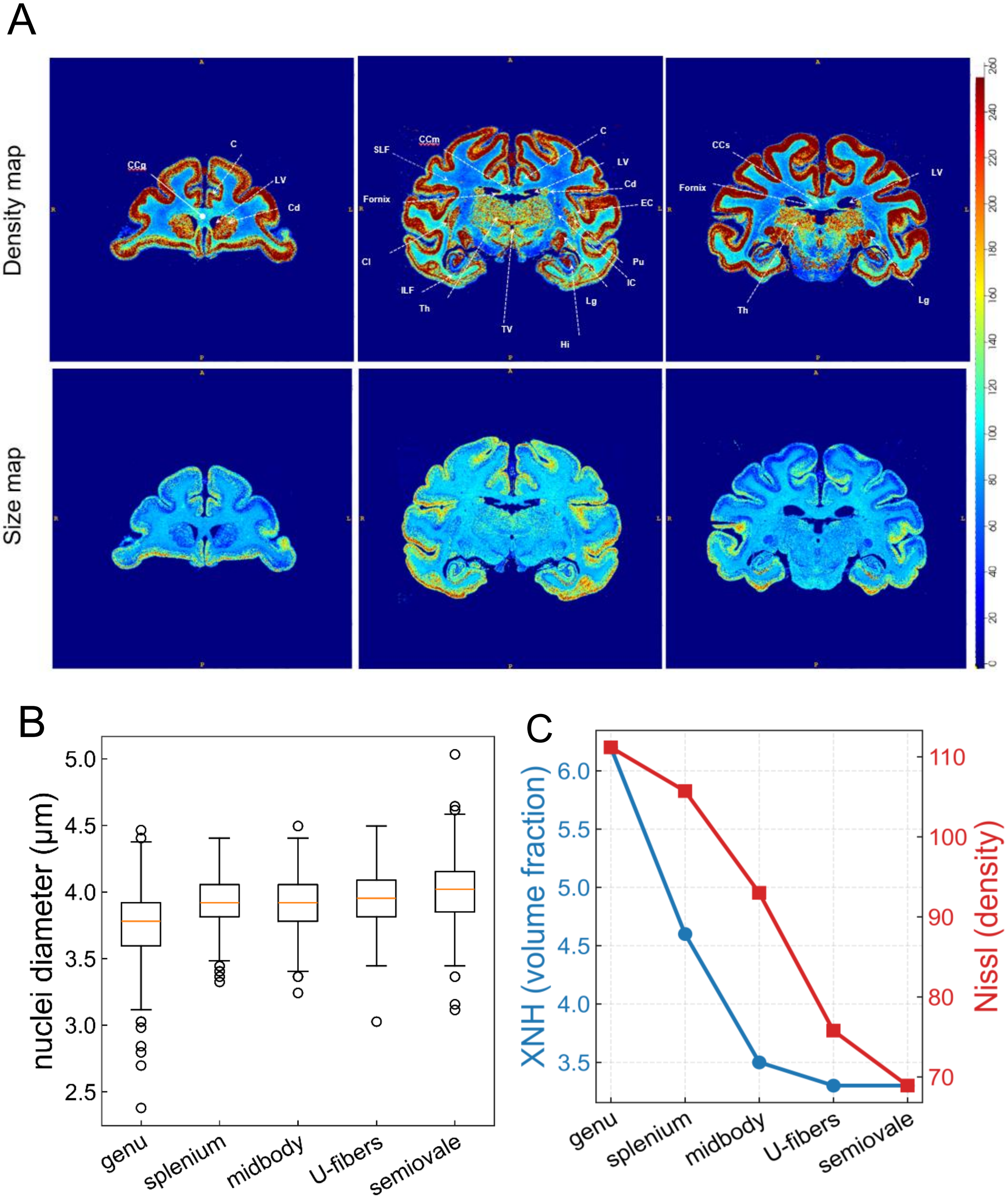


**Figure S8.** Nissl stain analysis of age-matched monkey brain. (**A**) In total, 128 sections covering the anteroposterior extent of the brain were analyzed. Selected coronal views corresponding to the genu, midbody, and splenium of the corpus callosum. The top row shows images color-coded by cell number density, with expectedly higher cellular density in the cortex and deep gray matter (warmer colors). Some WM regions, such as the corpus callosum, superficial WM, and ILF, also show higher cell density. The bottom row shows coronal sections color-coded by cell nuclei area, which is consistent across WM and slightly larger in the cortex. (**B**) Nuclei diameter across different regions within the 3D ROI drawn at the same sampling location as the XNH. (**C**) Volume fraction of cells across different regions; a similar trend was observed in Nissl-stained cell density obtained from ROIs corresponding to the XNH sampling location. C, cingulum bundle; Cd, caudate nucleus; CCg, corpus callosum (genu), CCs, corpus callosum (splenium), CCm, corpus callosum (midbody); Cl, claustrum; EC, external capsule; Fornix, fornix (body); Hi, hippocampus; IC, internal capsule; ILF, inferior longitudinal fasciculus; Lg, lateral geniculate nucleus; LV, lateral ventricle; Pu, putamen; SLF, superior longitudinal fasciculus; Th, thalamus; TV, third ventricle.

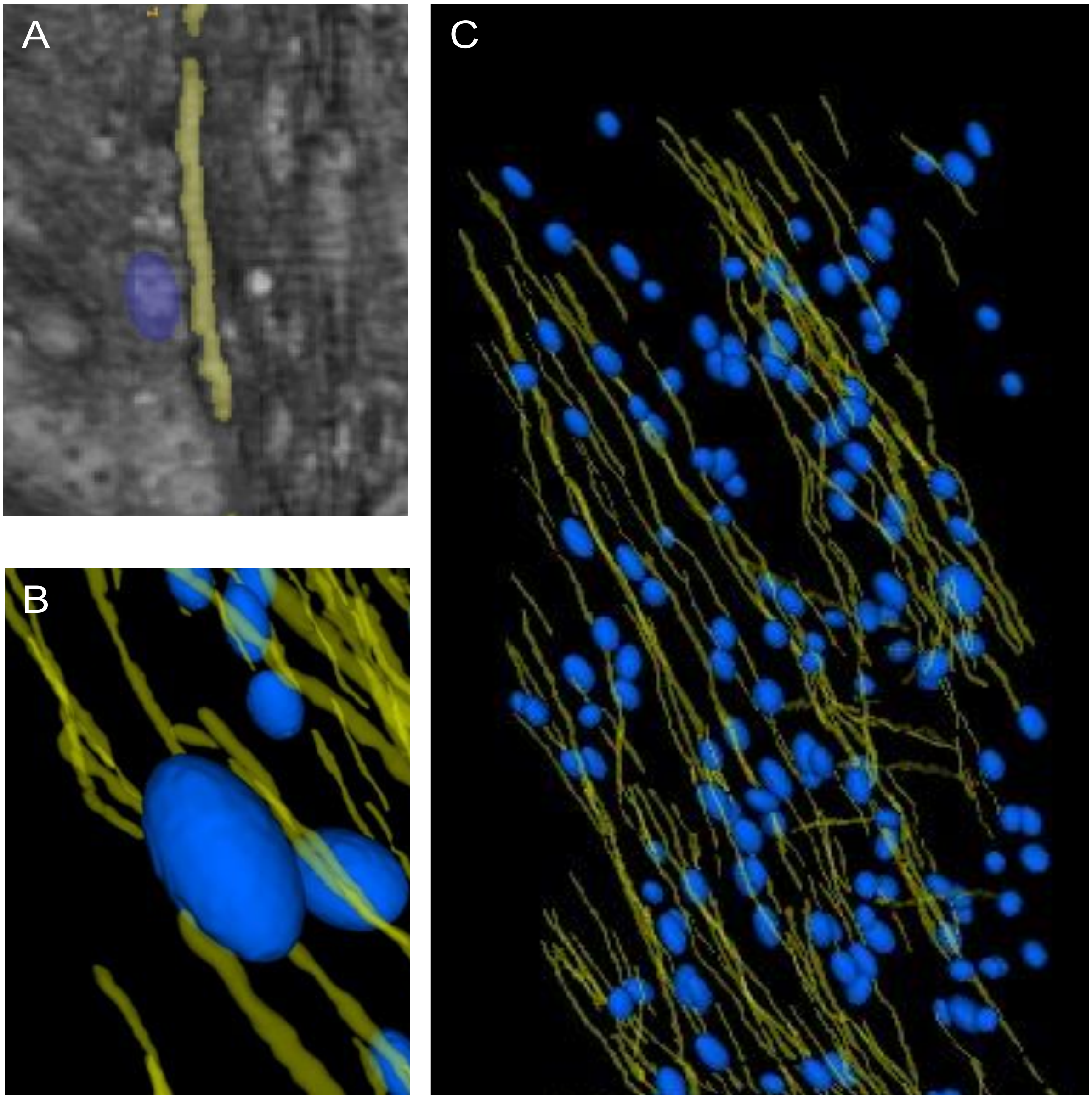

**Figure S9.** Elongation of cell bodies (blue) along the neighboring axons in the genu (yellow). (**A**) XNH image from the genu with segmented axons and cell bodies. (**B**) 3D reconstruction of individual cell bodies and axons in the genu. (**C**) Zoomed-in view of the reconstructed meshes. Note: To better illustrate this alignment, we replaced each cell body with an ellipsoid with the same 3D axis lengths.

**Table S1. Morphological characteristics of segmented vacuoles. N shows the number of segmented objects from each region.**

| Morphological feature | Statistic | genu (n=410) | splenium (n=980) | midbody (n=1435) | U-fibers (n=629) | semiovale (n=1700) |
|---|---|---|---|---|---|---|
| **Volume ($\mu m^3$)** | Mean ± SD | 104.99 ± 55.04 | 134.06 ± 86.81 | 155.84 ± 100.46 | 136.84 ± 89.20 | 167.94 ± 128.76 |
| | Median [IQR] | 90.99 [67.13, 127.39] | 105.65 [72.04, 169.19] | 125.88 [82.44, 200.44] | 111.38 [78.10, 170.12] | 126.38 [81.72, 210.16] |
| **Surface area ($\mu m^2$)** | Mean ± SD | 125.49 ± 43.89 | 155.37 ± 73.48 | 168.70 ± 83.97 | 160.29 ± 76.31 | 175.32 ± 99.05 |
| | Median [IQR] | 116.01 [93.27, 143.88] | 134.22 [102.64, 188.29] | 145.45 [108.12, 205.11] | 141.28 [109.45, 187.64] | 145.90 [107.36, 211.83] |
| **Diameter (μm)** | Mean ± SD | 5.72 ± 0.86 | 6.12 ± 1.17 | 6.42 ± 1.27 | 6.17 ± 1.16 | 6.52 ± 1.45 |
| | Median [IQR] | 5.58 [5.04, 6.24] | 5.87 [5.16, 6.86] | 6.22 [5.40, 7.26] | 5.97 [5.30, 6.87] | 6.23 [5.38, 7.38] |
| **Longest principal axis (μm)** | Mean ± SD | 7.64 ± 1.87 | 8.96 ± 2.37 | 9.45 ± 3.35 | 9.17 ± 2.75 | 9.55 ± 3.58 |
| | Median [IQR] | 7.16 [6.49, 8.31] | 8.53 [7.22, 10.27] | 8.57 [7.38, 10.42] | 8.59 [7.47, 10.10] | 8.54 [7.19, 10.64] |
| **Intermediate principal axis (μm)** | Mean ± SD | 5.60 ± 0.91 | 6.01 ± 1.35 | 6.47 ± 1.53 | 6.30 ± 1.37 | 6.59 ± 1.69 |
| | Median [IQR] | 5.41 [4.94, 6.20] | 5.76 [5.00, 6.77] | 6.22 [5.36, 7.27] | 6.10 [5.28, 7.10] | 6.24 [5.37, 7.43] |
| **Shortest principal axis (μm)** | Mean ± SD | 4.75 ± 0.80 | 4.83 ± 0.98 | 5.09 ± 1.09 | 4.79 ± 1.08 | 5.16 ± 1.19 |
| | Median [IQR] | 4.60 [4.19, 5.18] | 4.65 [4.11, 5.37] | 4.90 [4.27, 5.81] | 4.63 [4.01, 5.42] | 4.90 [4.28, 5.86] |
| **Sphericity** | Mean ± SD | 0.84 ± 0.05 | 0.80 ± 0.06 | 0.82 ± 0.07 | 0.79 ± 0.06 | 0.82 ± 0.07 |

| | | | | | | |
|---|---|---|---|---|---|---|
| | Median [IQR] | 0.85 [0.83, 0.87] | 0.81 [0.77, 0.85] | 0.83 [0.80, 0.86] | 0.80 [0.76, 0.83] | 0.84 [0.80, 0.87] |
| **Elongation ratio** | Mean ± SD | 1.36 ± 0.23 | 1.49 ± 0.36 | 1.48 ± 0.32 | 1.40 ± 0.32 | 1.43 ± 0.31 |
| | Median [IQR] | 1.33 [1.18, 1.47] | 1.42 [1.24, 1.65] | 1.42 [1.25, 1.67] | 1.33 [1.20, 1.53] | 1.36 [1.22, 1.57] |
| **Fractional Anisotropy (FA)** | Mean ± SD | 0.44 ± 0.16 | 0.54 ± 0.16 | 0.52 ± 0.16 | 0.54 ± 0.16 | 0.51 ± 0.17 |
| | Median [IQR] | 0.41 [0.32, 0.53] | 0.54 [0.42, 0.65] | 0.51 [0.40, 0.63] | 0.53 [0.42, 0.65] | 0.49 [0.39, 0.62] |
| **Eccentricity** | Mean ± SD | 0.75 ± 0.09 | 0.82 ± 0.08 | 0.81 ± 0.09 | 0.83 ± 0.09 | 0.80 ± 0.10 |
| | Median [IQR] | 0.76 [0.69, 0.82] | 0.83 [0.77, 0.88] | 0.82 [0.76, 0.87] | 0.84 [0.78, 0.89] | 0.81 [0.75, 0.87] |

**Table S2. Morphological characteristics of axons. N shows the number of individual axons segmented in 3D from each region.**

| Morphological feature | Statistic | genu (n=363) | splenium (n=1014) | midbody (n=876) | semiovale (n=987) | U-fibers (n=1001) | WM_cortex (n=489) |
|---|---|---|---|---|---|---|---|
| **Diameter (µm)** | Mean ± SD | 1.22 ± 0.25 | 1.95 ± 0.40 | 2.47 ± 0.62 | 3.23 ± 1.23 | 2.49 ± 1.07 | 1.59 ± 0.35 |
| | Median [Q1, Q3] | 1.14 [1.04, 1.37] | 1.87 [1.66, 2.18] | 2.37 [2.02, 2.76] | 2.85 [2.31, 3.93] | 2.11 [1.74, 2.85] | 1.51 [1.33, 1.75] |
| **Within-axon CoV** | Mean ± SD | 0.16 ± 0.05 | 0.15 ± 0.04 | 0.15 ± 0.03 | 0.17 ± 0.06 | 0.18 ± 0.06 | 0.13 ± 0.04 |
| | Median [Q1, Q3] | 0.15 [0.13, 0.18] | 0.15 [0.12, 0.17] | 0.15 [0.13, 0.17] | 0.16 [0.13, 0.20] | 0.16 [0.13, 0.20] | 0.13 [0.11, 0.15] |
| **Eccentricity** | Mean ± SD | 0.61 ± 0.06 | 0.70 ± 0.04 | 0.71 ± 0.05 | 0.71 ± 0.06 | 0.73 ± 0.06 | 0.71 ± 0.08 |
| | Median [Q1, Q3] | 0.62 [0.57, 0.66] | 0.70 [0.67, 0.72] | 0.71 [0.68, 0.74] | 0.71 [0.68, 0.75] | 0.73 [0.70, 0.77] | 0.72 [0.65, 0.77] |
| **Tortuosity** | Mean ± SD | 1.02 ± 0.02 | 1.02 ± 0.01 | 1.04 ± 0.02 | 1.13 ± 0.13 | 1.10 ± 0.11 | 1.03 ± 0.07 |

| | | | | | | | |
|---|---|---|---|---|---|---|---|
| | Median [Q1, Q3] | 1.02 [1.01, 1.02] | 1.02 [1.02, 1.03] | 1.04 [1.03, 1.05] | 1.09 [1.05, 1.16] | 1.06 [1.04, 1.12] | 1.02 [1.01, 1.03] |
| **Max deviation from straight line (µm)** | Mean ± SD | 2.42 ± 1.82 | 4.45 ± 3.20 | 8.80 ± 6.97 | 17.49 ± 14.68 | 9.91 ± 8.07 | 4.13 ± 4.95 |
| | Median [Q1, Q3] | 1.90 [1.25, 2.82] | 3.58 [2.30, 5.63] | 6.86 [4.47, 10.67] | 13.36 [7.35, 23.17] | 7.26 [4.34, 13.14] | 3.01 [2.08, 4.38] |
| **Inclination Angle of axons from main bundle direction (degrees)** | Mean ± SD | 14.33 ± 14.45 | 6.7 ± 5.25 | 14.08 ± 8.93 | 39.65 ± 21.8 | 36.52 ± 23.16 | 21.7 ± 14.6 (population 1), 16.4 ± 14.3 (population 2) |
| | Median [Q1, Q3] | 10.57 [6.84, 15.5] | 5.75 [3.58, 8.6] | 12.45 [7.2, 19.61] | 36.86 [21.97, 54.13] | 29.5 [19.56, 49.44] | 18.8 [8.7, 33.23] (population 1) 12.4 [6.15, 23.66] (population 2) |
| **Orientation Dispersion Index (ODI)** | One value per region | 0.0418 | 0.0112 | 0.0288 | NA | NA | 0.057 (population 1) 0.54 (population 2) |
| **Dispersion Anisotropy (DA)** | One value per region | 0.796 | 0.226 | 0.97 | NA | NA | 0.92 (population 1), 0.765 (population 2) |

**Table S3. Morphological characteristics of individually segmented cells. N shows the number of individual cells in each region.**

| Morphological feature | Statistic | genu (n=278) | splenium (n=144) | midbody (n=478) | U-fibers (n=217) | semiovale (n=740) | WM_cortex (n=356) |
|---|---|---|---|---|---|---|---|
| **Volume ($\mu m^3$)** | Mean ± SD | 260.72 ± 99.56 | 242.07 ± 97.61 | 205.09 ± 60.81 | 308.46 ± 111.93 | 314.17 ± 162.90 | 243.28 ± 178.06 |
| | Median [Q1, Q3] | 251.04 [195.29, 319.43] | 226.20 [169.21, 288.54] | 201.88 [158.44, 247.44] | 313.35 [246.27, 363.66] | 267.25 [198.06, 384.16] | 184.12 [112.97, 322.00] |
| **Surface area ($\mu m^2$)** | Mean ± SD | 233.09 ± 61.03 | 212.98 ± 57.36 | 190.63 ± 38.65 | 256.94 ± 63.69 | 262.01 ± 102.11 | 208.79 ± 103.29 |
| | Median [Q1, Q3] | 231.47 [193.75, 271.82] | 202.16 [171.46, 243.71] | 188.94 [161.62, 217.58] | 261.42 [221.47, 289.97] | 232.57 [190.65, 305.32] | 181.96 [130.86, 265.38] |
| **Diameter (μm)** | Mean ± SD | 7.81 ± 0.97 | 7.60 ± 0.99 | 7.25 ± 0.72 | 8.27 ± 0.99 | 8.21 ± 1.37 | 7.34 ± 1.73 |
| | Median [Q1, Q3] | 7.83 [7.20, 8.48] | 7.56 [6.86, 8.20] | 7.28 [6.71, 7.79] | 8.43 [7.78, 8.86] | 7.99 [7.23, 9.02] | 7.06 [6.00, 8.50] |
| **Longest principal axis (μm)** | Mean ± SD | 10.70 ± 1.84 | 10.08 ± 2.06 | 8.97 ± 1.23 | 10.32 ± 1.61 | 11.27 ± 3.56 | 9.00 ± 2.37 |
| | Median [Q1, Q3] | 10.77 [9.31, 11.97] | 9.83 [8.62, 11.23] | 8.86 [8.13, 9.70] | 10.43 [9.36, 11.27] | 10.09 [8.88, 12.57] | 8.61 [7.19, 10.41] |
| **Intermediate principal axis (μm)** | Mean ± SD | 7.37 ± 1.03 | 7.24 ± 1.06 | 7.18 ± 0.78 | 8.26 ± 1.07 | 8.01 ± 1.36 | 7.39 ± 1.78 |
| | Median [Q1, Q3] | 7.26 [6.71, 8.03] | 7.11 [6.56, 7.88] | 7.13 [6.58, 7.69] | 8.25 [7.67, 8.83] | 7.85 [7.07, 8.78] | 7.14 [5.95, 8.63] |

| | | | | | | | |
|---|---|---|---|---|---|---|---|
| **Shortest principal axis (μm)** | Mean ± SD | 6.34 ± 0.76 | 6.37 ± 0.99 | 6.19 ± 0.65 | 7.00 ± 0.87 | 6.78 ± 1.01 | 6.32 ± 1.49 |
| | Median [Q1, Q3] | 6.26 [5.85, 6.80] | 6.18 [5.85, 7.06] | 6.20 [5.71, 6.65] | 7.02 [6.52, 7.52] | 6.76 [6.13, 7.44] | 6.07 [5.11, 7.47] |
| **Sphericity** | Mean ± SD | 0.84 ± 0.02 | 0.87 ± 0.04 | 0.87 ± 0.03 | 0.85 ± 0.02 | 0.84 ± 0.05 | 0.86 ± 0.03 |
| | Median [Q1, Q3] | 0.84 [0.82, 0.85] | 0.87 [0.84, 0.90] | 0.88 [0.87, 0.89] | 0.85 [0.84, 0.87] | 0.86 [0.82, 0.88] | 0.87 [0.84, 0.88] |
| **Fractional Anisotropy** | Mean ± SD | 0.50 ± 0.13 | 0.44 ± 0.20 | 0.36 ± 0.11 | 0.37 ± 0.11 | 0.44 ± 0.19 | 0.34 ± 0.13 |
| | Median [Q1, Q3] | 0.51 [0.41, 0.61] | 0.46 [0.32, 0.59] | 0.36 [0.28, 0.43] | 0.36 [0.29, 0.45] | 0.41 [0.30, 0.56] | 0.32 [0.25, 0.42] |
| **Eccentricity** | Mean ± SD | 0.79 ± 0.07 | 0.71 ± 0.22 | 0.71 ± 0.08 | 0.72 ± 0.08 | 0.75 ± 0.11 | 0.68 ± 0.12 |
| | Median [Q1, Q3] | 0.80 [0.74, 0.84] | 0.77 [0.68, 0.84] | 0.72 [0.65, 0.76] | 0.72 [0.66, 0.78] | 0.76 [0.67, 0.84] | 0.70 [0.63, 0.77] |
